# Neural progenitors adjust cell-cell communication and their cell cycle after tissue perturbation to ensure normal brain development

**DOI:** 10.64898/2026.12.06.771676

**Authors:** Beatriz López-Amo Calvo, Lara Harringer, Joyce Greisch, Elisa Gabassi, Angeliki Spathopoulou, Magdalena Novak, Nicole Amberg, Frank Edenhofer, Christopher Esk

## Abstract

During human brain development, cellular lineages are constantly altered by genetic and environmental perturbations, yet overall brain development is largely maintained due to neural progenitor cells’ (NPCs) proliferation plasticity. How neural progenitors carry out this replenishment response remains poorly understood. Here, we use a human chimeric brain organoid model of controlled, targeted cellular depletion to dissect the cellular and molecular basis of tissue-mediated growth control. Using microscopy, flow cytometry, time-resolved transcriptomics and lineage-resolved single cell RNA sequencing, we demonstrate that partially perturbed organoids preserve overall cell type composition and temporal fate acquisition while undergoing a rapid expansion of replenishing, fast-growing lineages. This response is driven by accelerated cell-cycle progression and extensive rewiring of cell-cell communication by developmental and extracellular matrix ligand–receptor pathways. We identify the extracellular signaling molecule pleiotrophin as a supportive factor for progenitor replenishment. Our findings reveal a compensatory strategy in which neural progenitors restore tissue homeostasis not via symmetric self-expansion, but by dynamically adjusting proliferative speed and signaling interactions while broadly preserving developmental timing. These insights provide an understanding of tissue-mediated growth control and how human neural tissue withstands and repairs structural disruption, with implications for developmental neurobiology and regenerative strategies.

## INTRODUCTION

During mammalian brain development, neural progenitor cells initially expand through proliferative symmetrical divisions and progressively shift towards asymmetric neurogenic divisions to generate the diverse neuronal populations of the cortex (Götz and Huttner, 2005; Molyneaux et al., 2007). The timing and regulation of these cell type population transitions are species-dependent and driven both by cell-internal transcriptional programs as well as intracellular and extracellular cues (Lancaster, 2024; Long and Huttner, 2019; Nowakowski et al., 2025; Wallace and Pollen, 2024). Disruption of neurogenesis by inherited mutations in progenitors may cause abnormal cortical development that could result in neurodevelopmental and neuropsychiatric disorders (Eichmüller and Knoblich, 2022; Jayaraman et al., 2018; Zhou et al., 2024). An additional source of potentially deleterious genomic alterations acquired by progenitors includes environmental factors (Pugsley et al., 2022). Furthermore, individual progenitor cells undergoing cell division accumulate mutations, with an average of 1.3-1.4 single nucleotide variations (SNVs) occurring during each round of cell division in human brain development, passed on to the progenitors´ lineages (Bae et al., 2018; Werner et al., 2020). Larger genomic rearrangements have also been observed in the developing human brain, further increasing the risk posed to normal development (Shao et al., 2026). Despite these genetic risks, most individuals develop healthy brains, suggesting an internal compensatory growth capacity by unaffected progenitor lineages to balance altered progeny number from neural progenitor cells that accumulate deleterious genetic insults.

Direct evidence for the existence of such an internal compensatory growth mechanism in human brain development does not exist. Nonetheless, indirect studies point towards a role of adjusted progenitor cell proliferation as buffers for imbalanced growth. Post-mortem studies of single nuclei from individual neurons in adult human brains have shown that their genomic DNA is highly mosaic, with several thousand different SNVs observed in single donors. Detected SNVs were used to retrospectively delineate lineage relationships among neurons. These studies indicate that post-mortem brain lineages are highly variable in size (Bae et al., 2018; Bizzotto et al., 2021; Breuss et al., 2022; Lodato et al., 2015). Such lineage size variability found in healthy developed brains is consistent with plastic long-lived dividing cells compensating aberrant growth patterns of lineages that acquired deleterious mutations.

It is impossible to directly track variable lineage sizes and compensatory growth mechanisms in humans, however, in other models including mice, *in vitro* human brain slices and *in vitro* human brain organoids, extensive lineage size variability spanning multiple log scales has been found (Delgado et al., 2021; Gao et al., 2014; Keefe et al., 2025; Klingler and Jabaudon, 2020; Lindenhofer et al., 2024; Llorca et al., 2019; Stouffer et al., 2026). Large, fast-growing lineages were additionally observed to contain a substantial proportion of long-lived symmetrically dividing progenitors lasting long after the onset of neurogenesis (Coquand et al., 2024; Elkabetz, 2024; Lindenhofer et al., 2024; Llorca and Marín, 2020; Pflug et al., 2024). Together these data indicate that, while overall brain development is stereotypical in terms of cell type generation and timing on a population level, individual progenitor lineages are quite variable. This lineage size variability is likely in response to variations in some progenitors acquiring SNVs affecting their individual proliferation with other progenitors compensating to balance overall tissue development indicating a tissue-mediated growth control activity. Evidence supporting progenitors’ progeny production being responsive to their tissue environment include their response to disrupted microenvironment (Chiaradia et al., 2023) and compensatory proliferation in chimeric organoids grown from mixtures of cells with defined genetic disturbances in subsets of cells (Lindenhofer et al., 2024). However, it is unclear how adapting progenitors exert tissue-mediated growth control mechanistically to respond to perturbed environment and thereby ensure overall robust development of brain tissue.

Here we monitor the replenishment response of cells in brain organoids following growth-perturbation of neighbouring cells and analyze how responsive progenitor cells perform tissue-mediated growth control in terms of timing, cell division adaptation, lineage adjustment and signaling. We find that replenishing progenitors accelerate their cell cycle, while maintaining cell fate commitment and timing of neurogenesis. This points to developmental timing and fate acquisition being uncoupled from cell cycle control mechanisms. Replenishing progenitors adjust their transcriptional profile including a signaling boost via extracellular signaling molecules including pleiotrophin (PTN). This characterization of tissue-mediated growth control and replenishment details tissue-intrinsic adjustments to insults occurring during brain development ensuring overall normal tissue formation.

## RESULTS

### Modeling tissue-mediated growth control at maximum replenishment

Previous work has established that, in a chemically inducible tissue replenishment brain organoid model, 20% replenishment-capable cells may compensate for 80% growth perturbed cells, such that 30 days after growth perturbation induction (at organoid development day 10) organoids are fully restored (Lindenhofer et al., 2024). This model is based on chimeric organoids containing two cell types: Wildtype (WT) cells, susceptible to puromycin-induced growth inhibition (perturbed population), and the cell population of interest, unperturbed cells carrying a puromycin-resistance and a GFP reporter transgene. We confirmed that chimeric organoids with puromycin-induced perturbation starting at day 10 (Lindenhofer et al., 2024) could fully recapitulate replenishment (Figure S1). We then adjusted the experimental setup of chimeric organoids containing 80% WT cells and 20% cells transgenic for GFP-puromycin to induce WT cell perturbation by puromycin addition at a later time point, day 16. This time point represents a developmental stage when most progenitors divide asymmetrically and neurogenesis has already started. We followed the replenishment response over a tight time course of 4 weeks, measuring organoid sizes, cell type proportions and sampling for microscopic and transcriptomic analyses (Figure 1A). Organoids grew steadily over time, both in the presence and absence of puromycin, with puromycin-treated organoids remaining just slightly smaller than in unperturbed conditions (Figures 1B, C). In puromycin-treated organoids, the GFP-puromycin unperturbed population increased over time up to 75%, while maintaining a constant 20% ratio in non-treated organoids (Figures 1D, E). Therefore, as planned, GFP-puromycin expressing cells replenished the chimeric organoid size to near completion at day 44 of organoid culture, indicating that our chosen paradigm allows for studying the replenishment response of GFP-puromycin cells at maximum capacity. We also sampled organoids for their transcriptome over time to ask about the driving factors influencing gene expression changes. Among the different variable factors in the experiment (time, cell type, treatment), principal component analysis indicated organoid age having the highest impact on primary and secondary principal component variance (Figure 1F). Therefore, organoid growth and differentiation are the defining influences rather than any expression changes puromycin may induce in perturbed cells. Only within each individual time point analyzed (days 20, 24, 31, 42) samples clustered by puromycin treatment condition (Figures 1G-J). Overall though, and especially compared to transcriptome changes defined by organoid age, the effect of puromycin on the transcriptomic state of organoids remained small.

**Figure 1.**
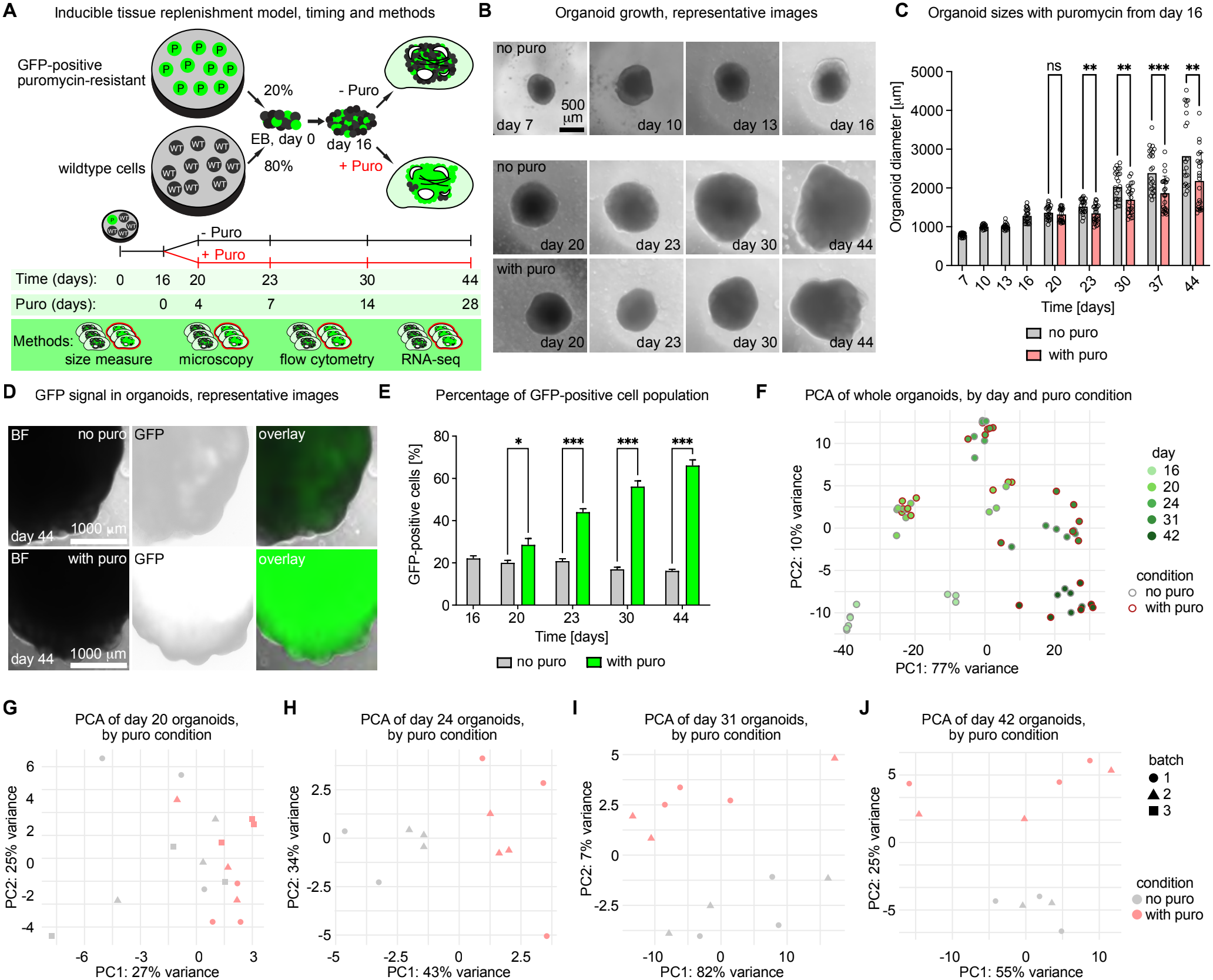
An inducible model to study replenishment in brain organoid tissue. (A) Scheme of brain organoid inducible replenishment paradigm: Brain organoids are seeded with 80% WT cells and 20% GFP-labelled, puromycin-resistant cells and treated from day 16 of culture onwards with puromycin to selectively inhibit 80% WT cells of organoids. Samples are collected and analyzed at puromycin treatment starting day and 4 days, 7 days, 14 days and 28 days after perturbation (overall organoid days 20, 23, 30, 44). (B) Representative bright field (BF) images of brain organoid growth over time. (C) Mean diameter size measurements in control and perturbed brain organoids over time. N=18-24; 9-12 organoids from 2 independent experiments. Mean ± SEM. Two-tailed unpaired Student’s t-test; *p < 0.05, **p < 0.01, ***p < 0.001, n.s., not significant. (D) Representative images of BF and GFP signal of no puro and with puro treated organoids at overall culturing day 44. (E) Percentage of GFP-positive cells in dissociated brain organoids at different time points assessed by flow cytometry. N=6, triplicate whole organoid measurements from 2 independent experiments. Mean ± SEM. Two-tailed unpaired Student’s t-test; *p < 0.05, **p < 0.01, ***p < 0.001, n.s., not significant. (F) Principal component analysis (PCA) of RNA-seq samples displaying first two principal components. PCA plot of whole organoids bulk RNA-seq samples taken at different time points, with samples labelled for collection day and puromycin condition. (G-J). Principal component analysis (PCA) of RNA-seq samples displaying first two principal components in organoids subsetted per time points day 20 (G), day 24 (H), day 31 (I) and day 42 (J). Samples labelled for puromycin condition and experimental repetition (batch).

### Replenishing progenitors maintain developmental timing while increasing cell division rates

Previously, we and others have found that human brain organoids maintain a significant proportion of symmetrically dividing progenitors long after the onset of neurogenesis (Coquand et al., 2024; Lindenhofer et al., 2024). This pool of plastic progenitors likely contributes to tissue replenishment upon perturbation of neighbouring cells by generating additional progeny. We considered two possible replenishment expansion models: (i) The pool of plastic progenitors may first expand with additional symmetric divisions to restore the progenitor pool required for normal development and only then resume normal neurogenesis. Alternatively, (ii) progenitors increase cell cycle speeds to make up for neighbouring perturbed cells, while maintaining neurogenic (asymmetric) divisions and overall developmental timing. We tested the first hypothesis by measuring progenitor and neuron fractions over time after puromycin-induced replenishment using established cell-type markers (PAX6 for progenitors and MAP2 for neurons), alongside GFP to identify the replenishing cells, by immunofluorescence imaging of brain organoid sections (Figure 2). The amount of GFP-positive organoid area increased only under conditions of replenishment induction (Figures 2A, B) in line with flow cytometry analysis (Figure 1D). When analysing the progenitor fraction (PAX6-positive) we did not observe any differences immediately after replenishment induction for two weeks and neither did the neuron area change between conditions (Figures 2C, D) with only a minor diversion observed at the latest time point. Concentrating on the GFP-puromycin-resistant replenishing population, we again did not observe an increase in PAX6-positive progenitors following puromycin treatment compared to non-treated control cultures (Figures 2E, F). Also, GFP- and MAP2-double-positive neuronal populations increased over time regardless of puromycin treatment. These analyses indicate that cell fate acquisition and timing are independent of puromycin-induced growth arrest in 80% of organoid cells and the induced replenishment activity of the unaffected 20% cells. In line with this finding, transcriptomic comparison of organoids with and without puromycin-induced replenishment identified GO terms “cytoplasmic translation” and “translational initiation” at the earliest time point analyzed (day 20). Various additional GO terms were identified at later individual time points with moderate significance (Figure S2). However, pantemporal analysis provided much stronger significance scores (Figure 2G) with identified GO terms including multiple cell cycle associated ones such as “regulation of chromosome separation” or “mitotic spindle organization”. Notably, this deep analysis did not reveal any processes pointing towards differential fate induction or developmental timing among top changed GO terms (Figure 2G).

**Figure 2.**
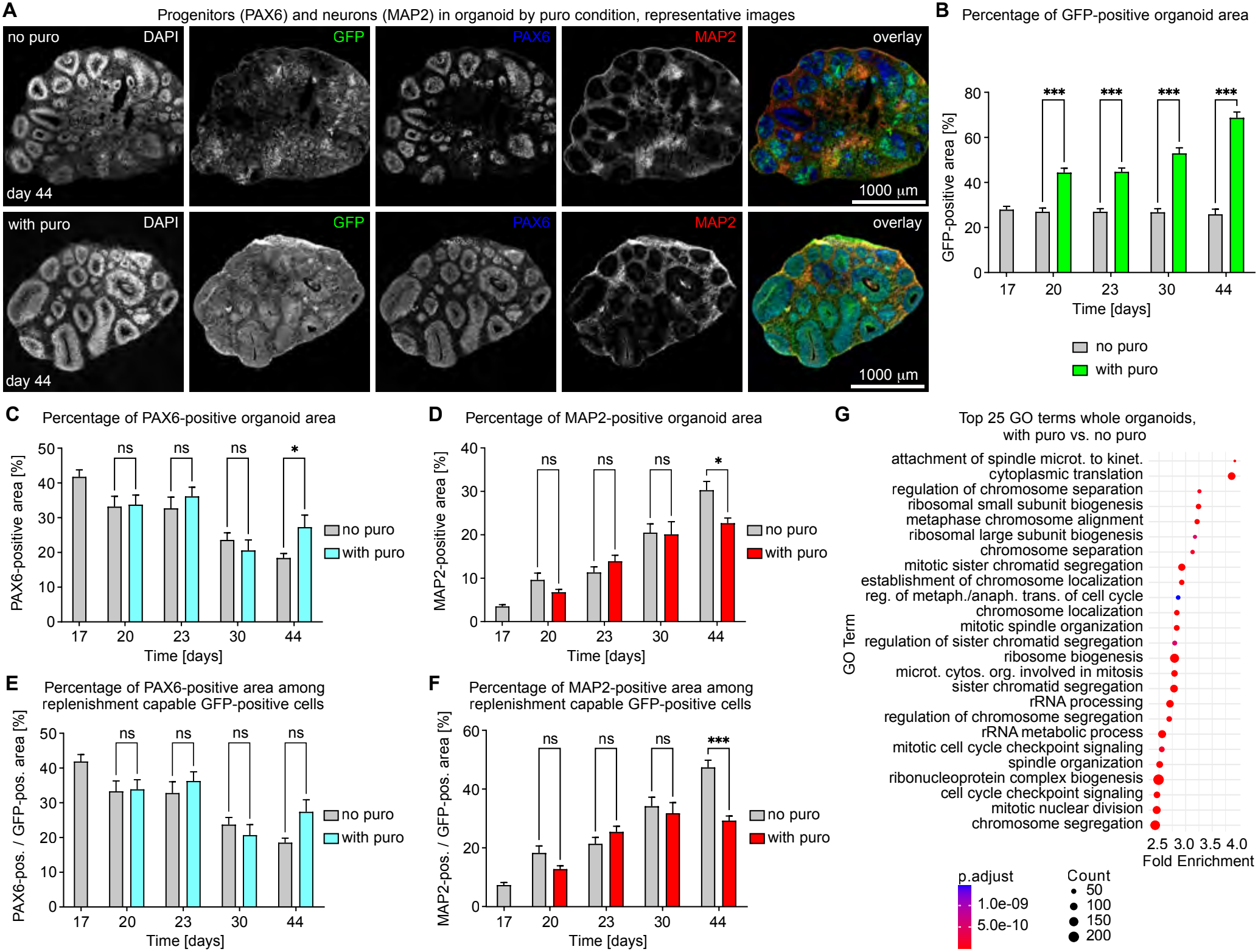
Brain organoids maintain cell type composition during replenishment. (A) Representative images of neural progenitor marker PAX6 and neuronal marker MAP2 together with nuclei (DAPI) and GFP signals in day 44 no puro and with puro conditions. (B) GFP-positive organoid area normalized to total area over time. Puro conditions indicated. N=12+, 2+ sections per organoid, 3 organoids from 2 independent experiments. Mean ± SEM. Two-tailed unpaired Student’s t-test; *p < 0.05, **p < 0.01, ***p < 0.001, n.s., not significant. (C) PAX6-positive organoid area normalized to total organoid area over time. Puro conditions indicated. N=12, 2+ sections per organoid, 3 organoids from 2 independent experiments. Mean ± SEM. Two-tailed unpaired Student’s t-test; *p < 0.05, **p < 0.01, ***p < 0.001, n.s., not significant. (D) MAP2-positive organoid area normalized to total organoid area over time. Puro conditions indicated. N=12+, 2+ sections per organoid, 3 organoids from 2 independent experiments. Mean ± SEM. Two-tailed unpaired Student’s t-test; *p < 0.05, **p < 0.01, ***p < 0.001, n.s., not significant. (E) PAX6-positive organoid area among GFP-positive area over time. Puro conditions indicated. N=12+, 2+ sections per organoid, 3 organoids from 2 independent experiments. Mean ± SEM. Two-tailed unpaired Student’s t-test; *p < 0.05, **p < 0.01, ***p < 0.001, n.s., not significant. (F) MAP2-positive organoid area among GFP-positive area over time. Puro conditions indicated. N=12+, 2 sections per organoid, 3 organoids from 2 independent experiments. Mean ± SEM. Two-tailed unpaired Student’s t-test; *p < 0.05, **p < 0.01, ***p < 0.001, n.s., not significant. (G) Top Gene Ontology (GO) terms of differentially expressed genes between puromycin-treated (with puro) and control (no puro) organoids.

The lack of changes in cell fate induction and neurogenesis timing combined with altered expression of cell cycle genes during replenishment prompted us to further consider the second hypothesis of possible progenitor behaviour during replenishment, a possible increase in cell cycle speed. We measured cells undergoing cell division in flow cytometry marked by >2N DNA content and found more GFP-positive cells actively cycling after puromycin-induced activation of their replenishment activity compared to control conditions (Figures 3A, B). This increase in actively cycling cells occurred immediately after replenishment induction and was maintained for two weeks, after which the proportion of cycling cells returned to normal levels at the latest time point measured. This transient increase in the proportion of cycling cells among the GFP-puromycin-resistant cell population was confirmed by microscopy using Ki67-labelling of mitotic cells. Measuring mitotic cells in both organoid total neural rosette progenitor zones, as well as concentrating only on the GFP-positive population, indicated higher levels of mitotic activity 1 and 2 weeks after replenishment induction and a return to normal levels of cell divisions after 4 weeks of replenishment response (Figures 3C-E). This contrasted the puromycin-targeted perturbed wildtype cell population (Figure S3). We asked in our transcriptome data if cell cycle associated genes (GO term “cell cycle”) could distinguish puromycin-treated organoids from untreated controls and indeed this subset of genes was able to unbiasedly sort organoids by condition at all time points, indicating that a transcriptional response of cell cycle adaptation is part of the tissue’s overall replenishment response (Figure 3F-I). Taken together, these data indicate that plastic progenitor cells capable of replenishing neighbouring perturbed cells do so by increasing their cell division rate. This increase in cell division rate is uncoupled from consistent temporal cell fate emergence on a population level.

**Figure 3.**
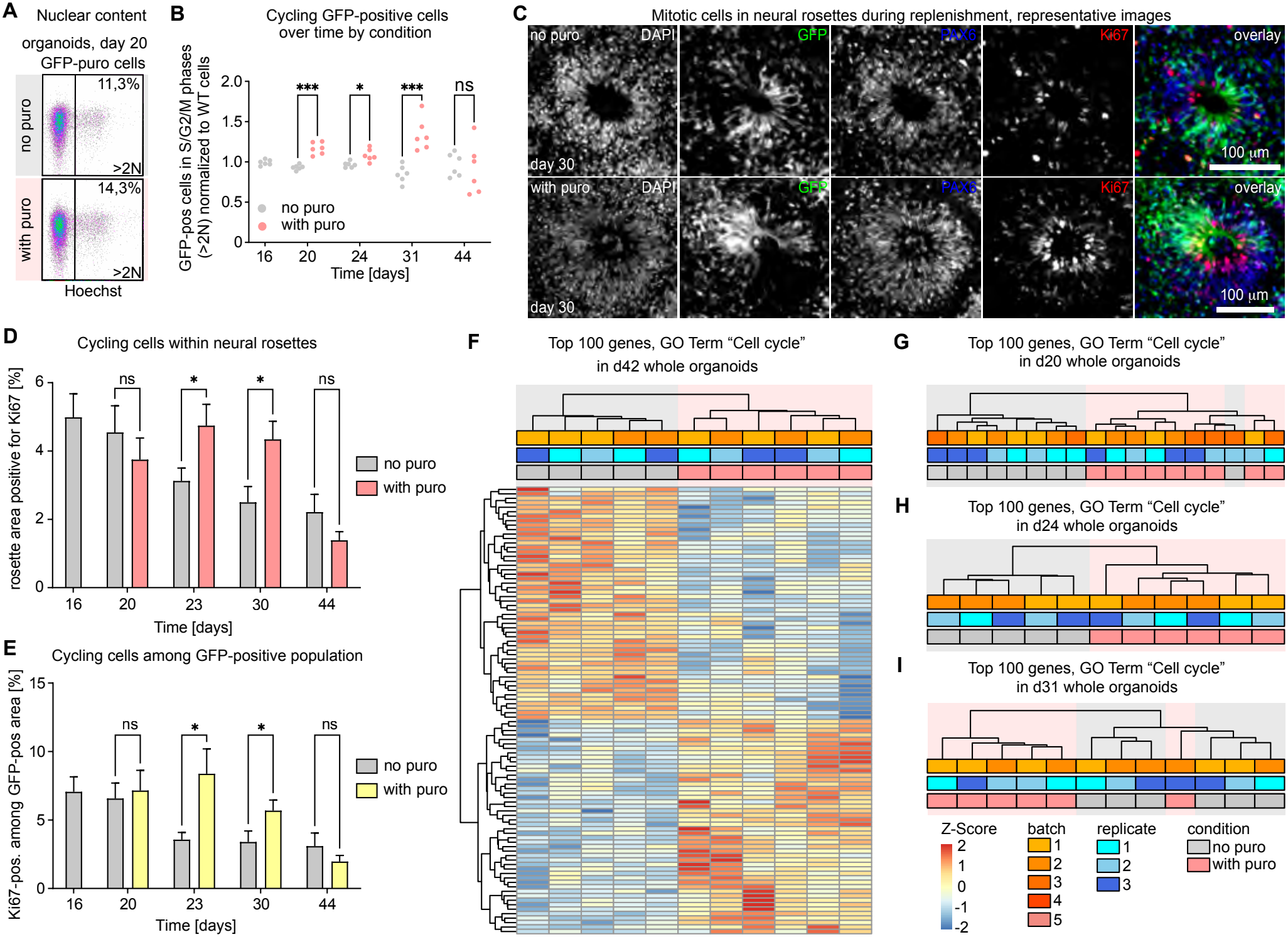
Replenishing cells tune their cell cycle to compensate growth perturbation. (A) Nuclear content measurements by Hoechst staining in flow cytometry. Day 20 brain organoid cells were gated on GFP-puromycin cells. Hoechst signal in no puro and with puro conditions is displayed with gating for >2N population indicated. (B) GFP-positive cells in S/G2/M cell cycle phases (>2N DNA content) in no puro and with puro conditions normalized to WT cells at indicated time points. N=6, triplicate whole organoid measurements from 2 independent experiments. Mean ± SEM. Two-tailed unpaired Student’s t-test; *p < 0.05, **p < 0.01, ***p < 0.001, n.s., not significant. (C) Representative images of GFP-positive cells, with neural progenitor marker PAX6 and mitotic marker Ki67 in rosettes of day 30 no puro and with puro conditions. (D) Proportion of Ki67-positive area in neural rosettes over time. Puro conditions indicated. N=18, 3 ROIs from 3 organoids from 2 independent experiments. Mean ± SEM. Two-tailed unpaired Student’s t-test; *p < 0.05, **p < 0.01, ***p < 0.001, n.s., not significant. (E) Proportion of Ki67-positive, GFP-positive area in neural rosettes over time. Puro conditions indicated. N=18, 3 ROIs from 3 organoids from 2 independent experiments. Mean ± SEM. Two-tailed unpaired Student’s t-test; *p < 0.05, **p < 0.01, ***p < 0.001, n.s., not significant. (F-I) Heatmap of unbiased sample clustering on top 100 GO term “Cell cycle” associated genes showing grouping of day 42 samples and gene expression on day 42 (F) or clustering only at days 20 (G), 24 (H) and 31 (I). Puro condition, experimental replicate (batch) and individual organoids indicated.

### Replenishing progenitors increase ECM and niche intracellular interactions

To understand how cells and lineages adjust their behaviour upon the need to replenish neighbouring perturbed cells in brain organoids, we performed barcoded lineage-resolved scRNA-seq at the stage of maximum replenishment. To this end we used our replenishment paradigm consisting of 80% wildtype cells susceptible to puromycin-induced growth inhibition and 20% GFP-puromycin resistant cells. We labelled 25% of the replenishment-capable cells (around 5 % of all organoid lineages) with a lentivirus carrying a BFP reporter together with an expressed, non-functional random lineage barcode. 5% of lineages are sufficient to represent overall lineage population behaviour (Lindenhofer et al., 2024). Following organoid development, including puromycin-induced replenishment at day 16, BFP-GFP double-positive cells from two non-treated control and two puromycin-treated replenishing organoids were collected at day 26 by fluorescence activated cell sorting (FACS) and subjected to scRNA-seq analysis (Figure 4A). Therefore, sequenced cells represent either lineages in control conditions or cells in lineages that may partake in replenishment (but not perturbed cells) 10 days after puromycin addition at the height of the replenishment response. After cell quality controls and lineage barcode association, we retained around 24K cells with high-quality transcriptomes. Uniform Manifold Approximation and Projection (UMAP) embedding yielded multiple clusters, including three main populations consisting of neural progenitor cells (ie. SOX2-positive), and two neuronal (DCX-positive) branches which contained excitatory (SLC17A6-positive) and inhibitory-fated (DLX2-positive) neurons (Figures 4B, C, Figures S4A-C). Further subclusters were annotated based on additional markers including cycling progenitors (Ki67-positive), intermediate progenitor cells (EOMES-positive) and inhibitory subtypes (SST-positive). Cluster connectivity analysis using igraph (Antonov et al., 2026) further supported solid cluster differences with three overarching progenitor, excitatory and inhibitory neuron superclusters (Figure S4D). Cells from all control organoids and puromycin-treated organoid samples contributed to all clusters, indicating overall good organoid reproducibility (Figure S4A). In line with microscopic analyses (Figure 2) we did not detect a major shift between progenitor and neuronal cells in replenishing organoids compared to controls (Figure S4E) nor were major differences in cell type contribution between organoid growth conditions observed (Figure 4C). This further supports the notion that replenishing cells do not adjust their overall temporal fate acquisition by expanding the progenitor pool. In contrast, cell cycle analyses of progenitor, excitatory neuron and inhibitory neuron superclusters using Tricycle (Zheng et al., 2022) revealed a higher fraction of progenitors actively cycling under replenishing conditions compared to normal conditions (Figure 4D, E). This is again in line with microscopic and flow cytometry analyses (Figure 3) and contrasts neuronal populations which showed an unaltered Tricycle profile between conditions (Figure 4F, G).

**Figure 4.**
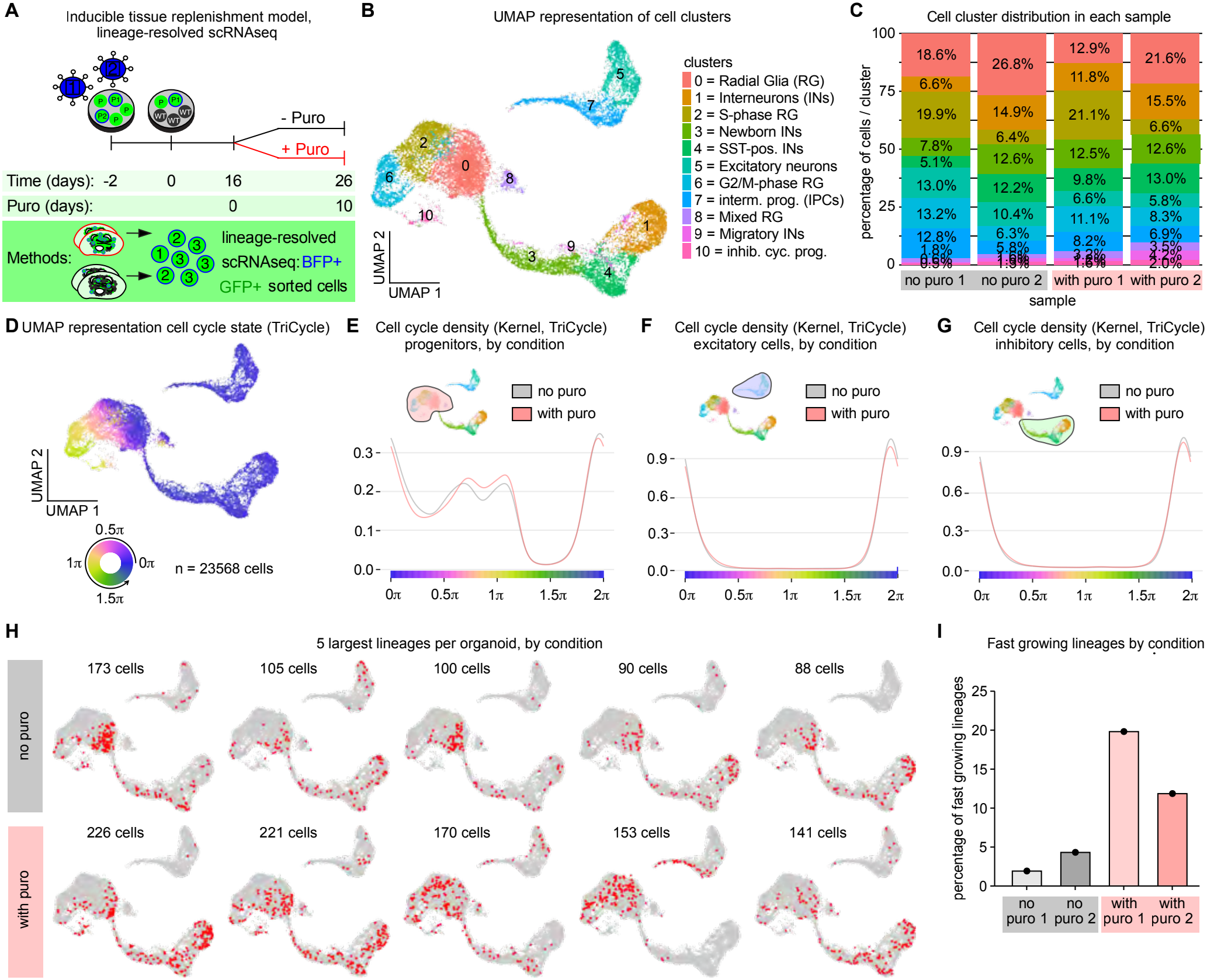
Replenishing organoids retain cell type composition while increasing cell cycle speed resulting in larger and more fast-growing lineages. (A) Scheme of lineage-resolved scRNA-seq experiment. Organoids were generated consisting of 5% BFP-labelled lineage barcode-expressing GFP-labelled puromycin resistant cells, 15% GFP-labelled puromycin-resistant and 80% WT cells. Organoids were treated with puromycin from day 16 onwards. At day 26, duplicate organoids were dissociated, sorted for BFP / GFP double positive cells, and processed for lineage-resolved scRNA-seq analysis. (B) UMAP representation of all cells from two control and two puromycin-treated samples, cell type cluster annotation indicated. (C) Cluster per cell type contribution separated by sample indicated. (D) UMAP representation color coded for cell cycle state based on TriCycle analysis. (E-G) Abundance histogram (Kernel density) of cells by cell cycle state in no puro and with puro conditions subset for progenitors (E), excitatory (F) and inhibitory (G) cells. (H) UMAP depiction of top 5 largest lineages in single no puro and with puro condition organoids. (I) Percentages of fast-growing lineages per individual sample in no puro and with puro condition as indicated.

When analysing the data on a lineage level, the increase in proliferation of replenishing progenitors results in larger lineages being formed (Figures 4H, I, Figure S4F) with the largest lineages containing over 200 cells in replenishing conditions. However, even the largest lineages in both normal and replenishing conditions contain neurons (Figure 4H). Among all lineages within each organoid, the number of fast-growing lineages (Lindenhofer et al., 2024; Pflug et al., 2024) that contain large numbers of symmetrical cell divisions was increased in the organoids under replenishing conditions (12.1% and 20.0%) compared to control conditions (2.1% and 4.5%) (Figure 4I, Figure S4F). Taken together, the lineage-resolved scRNA-seq data of replenishing cells underscores replenishing progenitors cycling faster while maintaining cell fate acquisition and developmental timing.

### Altered cell-cell and cell-ECM communication in replenishing progenitors

Progenitors replenishing neighbouring perturbed cells need to sense their neighbouring cells’ status to respond. We surmised progenitors sensing their surrounding could involve cell-cell and/or cell-ECM interactions. Therefore, we used CellChat (Jin et al., 2025) to infer cell-cell communication from our scRNA-seq data under control and replenishing conditions. CellChat infers cells’ incoming and outgoing signaling strengths from known receptor-ligand and ECM signaling pathways consisting of multiple genes, allowing comparisons among individual cell type clusters between conditions (Figure 5A). We found progenitor clusters with vastly increased incoming and outgoing interaction strengths during replenishment. Among them, radial glia and S-phase radial glia showed the strongest cellular communications. This contrasts excitatory neurons and interneurons, which displayed very little change in incoming and outgoing signaling activity under replenishment conditions compared to control. Interestingly, also intermediate progenitor signaling was not affected differentially by replenishment. On the individual signaling pathway level we found several to be upregulated in replenishment conditions, some of them in a significant manner (Figure 5B). These include ECM-cell interaction pathways such as the JAM and LAMININ signaling axes as well as pleiotrophin (PTN). Analysis of individual genes of these signaling axes indicated multiple changes, including both up- and downregulation of different genes in different cell types (Figure 5C). This variation in signaling activity was also reflected in the roles of cell types as senders, receivers, mediators or influencers, which varied across pathways. Progenitor cell types mostly drove the signaling, showing importance in all centrality score roles for the selected JAM, LAMININ and PTN signaling pathways (Figure S5A). A complementary analysis of our time-resolved whole organoid bulk RNA-seq data provided further evidence on cell-cell and cell-ECM importance during replenishment. The Top 100 genes of the joined GO term “extracellular space and matrix” was sufficient to sort samples by experimental replenishment condition (Figure 5D). This effect was observed not only during the early stages of replenishment (days 20, 24) but persisted to later stages (days 31, 42). The same GO term also sorted several scRNA-seq-based, cell type grouped, pseudobulk expression sets by conditions, including radial glia, G2/M phase radial glia and the mixed radial glia clusters (Figure S5B). In contrast, this GO term selection was unable to classify interneurons and excitatory neurons by condition. Overall, cell-cell and cell-ECM interactions are significantly altered in cells depending on their neighbouring cells’ perturbation status, particularly in progenitor cell types that must carry out extra cell divisions during replenishment.

**Figure 5.**
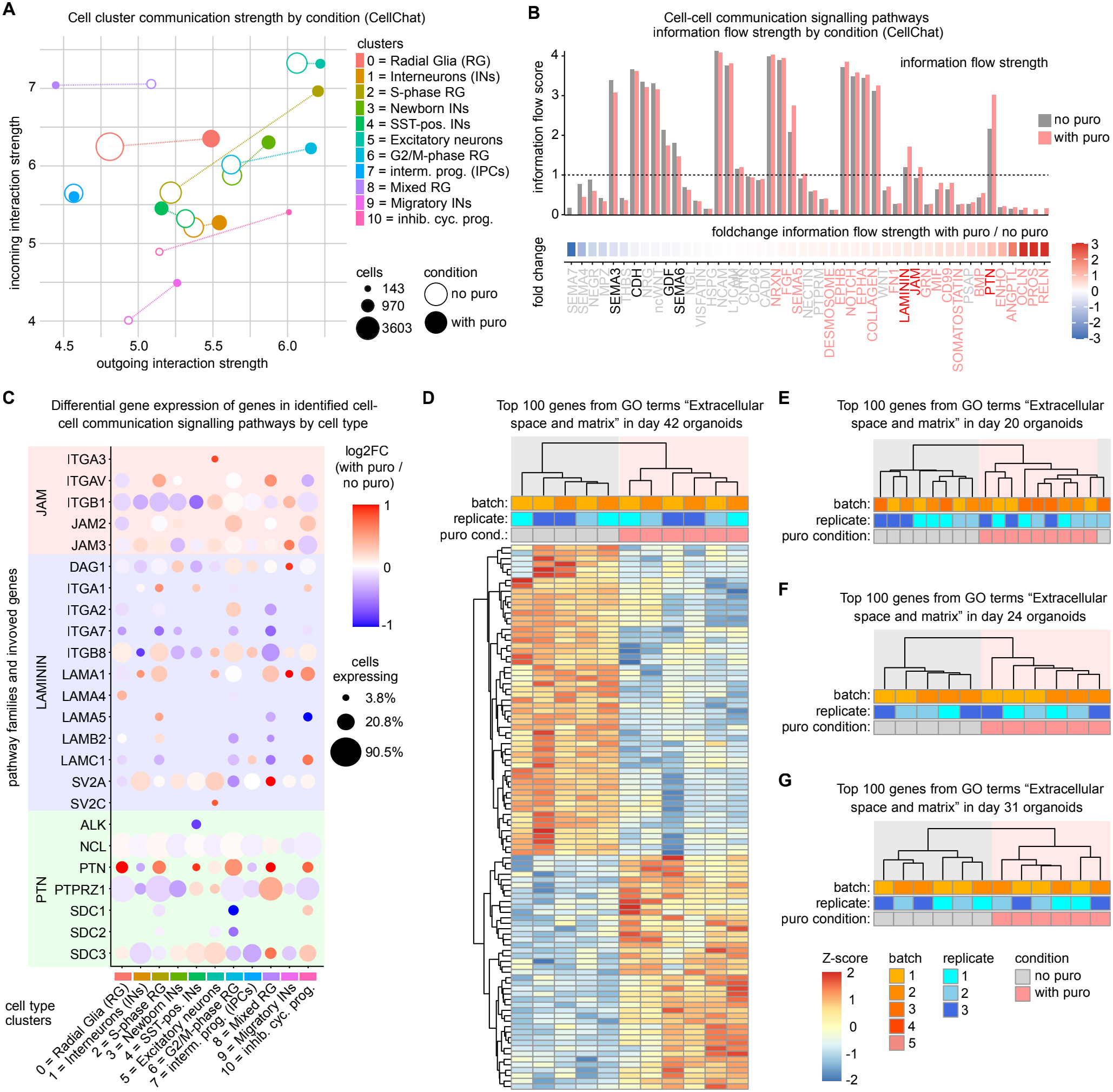
Replenishing cells increase their cellular interactions and modify their ECM signaling. (A) Scatter plot of cell-cell communication changes by cell types between no puro and with puro organoids based on CellChat analysis. (B) Information flow strength plot (top) of individual signaling pathways in no puro and with puro conditions ranked by fold-change of with puro to no puro condition (bottom). Pathways with information flow score higher than 1 and differing by at least 10% between conditions colored in darker shades. (C) Differential bubble plot of ligand and receptor genes expression involved in the highlighted signaling pathways in each cell type. (D-G) Heatmap of unbiased sample clustering on top 100 GO term “ECM” associated genes showing grouping of day 42 samples and gene expression on day 42 (D) or clustering only at days 20 (E), 24 (F) and 31 (G). Puro condition, experimental replicate (batch) and individual organoids indicated.

### PTN promotes replenishment by progenitors in the ventricular zone

Among the pathways displaying altered signaling strength during replenishment, the PTN axis stood out as the strongest upregulated pathway. Among pathway members, the namesake gene PTN stood out as being upregulated during replenishment in all progenitor type cell clusters but not in neuronal cell types (Figure 5C). Both the number of cells in progenitor clusters expressing PTN increased as well as the mean PTN expression (Figure 6A). In mouse adult neural stem cells PTN serves as a niche factor promoting adult neurogenesis (Li et al., 2023; Tang et al., 2019), and it is a pro-migratory signal for invading glioma (Qin et al., 2017). PTN is also expressed in other cell types i.e. astrocytes, where it has recently been implicated in neuronal control in Down Syndrome (Brandebura et al., 2025), oligodendrocytes and non-brain cell types. PTN is a heparin-binding growth factor secreted into the extracellular space. In many cases, PTN promotes proliferation and cellular plasticity within a niche by binding cellular receptors including the pro-differentiation transmembrane receptor Protein Tyrosine Phosphatase Receptor Type Z1 (PTPRZ1), on which PTN acts as an inhibitor. PTN signaling during cortical development is less explored, not least because PTN knockout mice display mostly normal brain development with only minor behavioral defects in adulthood (Krellman et al., 2014; Li et al., 2023). This indicates that in mice, under normal conditions PTN is dispensable for mouse cortical neurogenesis. In human developing brain samples and in brain organoids, PTN expression has been detected in progenitors (Braun et al., 2023; Naas et al., 2025; Pollen et al., 2015) and its receptor PTPRZ1 is considered a marker for highly proliferative outer radial glia because of its increased expression in this cell type (Pollen et al., 2015). We sought to verify and localize PTN protein expression in developing brain organoids and human embryo samples. In control organoids, immunofluorescence revealed diffuse PTN protein signal in the ventricular zone-like regions of neural rosettes (Figure 6B) reminiscent of adult mouse SVZ localization (Qin et al., 2017). Under replenishing conditions PTN staining appeared stronger suggestive of increased PTN deposition. We also detected PTN immunoreactivity around the radial glia-rich, cortical ventricular zone of human fetal brain at gestational week 25 (GW25) (Figure 6C). Of note, in whole fetal brain slices, PTN was also detected in the dentate gyrus, a brain region not recapitulated in our brain organoid model (Figure S6A). Given the upregulation of PTN during replenishment, we asked whether pharmacologically enhancing PTN activity would have a beneficial effect on replenishment. To this end we used MY10, a chemical that mimics PTN’s inhibitory effect on PTPRZ1 signaling (Fernández-Calle et al., 2018) (Figure 6D). We added MY10 to our puromycin-treated chimeric organoids and included puromycin-only and untreated organoids as controls (Figure 6E). Replenishing organoids supplemented with MY10 grew significantly larger than organoids treated with puromycin alone one week after replenishment induction. This indicates that boosting PTN activity by addition of MY10 indeed promotes replenishment (Figures 6F, S6B). Later stages of organoid development, characterized by larger neuron proportions, did not show significantly increased organoid sizes, despite a continuous trend still being present. Neural rosettes in MY10-treated samples appeared normal, as did PTN deposition in the neural rosettes (Figure S6C). This data is consistent with the notion of PTN upregulation after replenishment induction, and subsequent PTPRZ1 inhibition, promoting increased proliferation of replenishing progenitors. The PTN-PTPRZ1 signaling axis is thereby part of a regulated response in progenitor cells, linking the sensing of local cell loss to progenitor’s expansion, enabling the replenishment of neighboring perturbed cells to ensure normal brain organoid tissue development.

**Figure 6.**
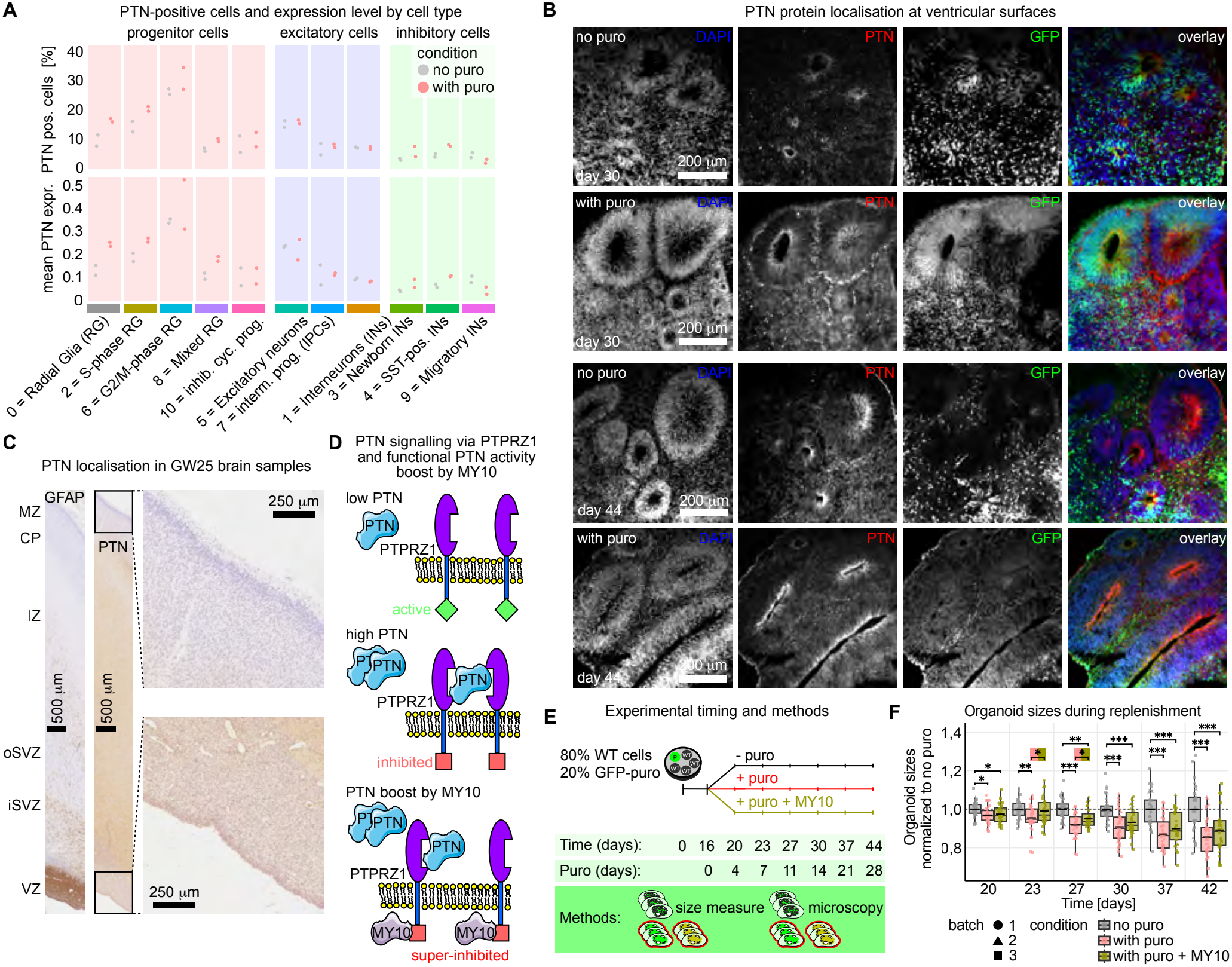
PTN activity promotes tissue replenishment. (A) Percentage of PTN expressing cells (top) and mean expression (bottom) by cell type cluster in no puro and with puro conditions. (B) Representative images of PTN protein localization in no puro and with puro conditions in day 30 and 44 brain organoid neural rosettes. (C) Representative images of cortical brain regions from a human GW 25 fetal brain stained for PTN protein (DAB) and nuclei (haematoxylin). Similar staining for GFAP on a consecutive slice indicates orientation. Zoom-ins to cortical plate and ventricular surface are indicated. (D) Scheme of PTN signaling through inhibitory effect on its receptor PTPRZ1 and pharmacological boosting of PTN activity by administration of MY10. (E) Scheme of brain organoid inducible replenishment experiments with PTN activity boosting by MY10. (F) Organoid size measurements over time with and without PTN activity on PTPRZ1 boosted by MY10. N=24-32 organoids from 3 independent organoid experiments. Mean ± SEM. Two-way Anova adjusted using Tukey correction: *p < 0.05, **p < 0.01, ***p < 0.001, n.s., not significant.

## DISCUSSION

Tissue development is a highly reproducible process, despite the necessity of cells to respond to constant internal and external variabilities. These may include external chemical insults, but also cell intrinsic disturbances, among them possible genomic rearrangements and the constant accumulation of SNVs during each cell division (Bae et al., 2018; Pugsley et al., 2022; Shao et al., 2026; Werner et al., 2020). While individual cells in lineages may be disrupted by such mutation accumulation, overall tissue development remains remarkably robust. This is due to tissue-mediated growth control, in which altered proliferation of some progenitors is compensated for by other neighbouring unaffected cells and lineages. The mechanisms behind tissue-mediated growth control are not clear. Here we show that adjusted growth during replenishment is driven by an increase of progenitor proliferation rather than by altered cell fate induction. Thereby, the ratio of neurons to progenitors is maintained during development under normal and replenishment conditions, indicative of developmental timing and cell cycle control being uncoupled.

Neurogenesis in the mammalian cortex is exercised by radial glia neural progenitor cells that initially expand through symmetrical divisions before switching to asymmetric divisions that generate intermediate progenitor cells and neurons. Individual progenitors produce different numbers of neurons, likely with a degree of stochasticity involved. However, on a combined lineage population and thereby tissue level, brain development is very well conserved in terms of timing and numbers of neurons emerging (Gao et al., 2014; Klingler and Jabaudon, 2020; Llorca et al., 2019; Llorca and Marín, 2020; Stouffer et al., 2026). Compared to mice, neuronal production from individual human progenitors appears more variable, including a larger proportion and relatively longer persistence of symmetric progenitor divisions (Bizzotto et al., 2021; Breuss et al., 2022; Coquand et al., 2024; Delgado et al., 2021; Elkabetz, 2024; Keefe et al., 2025; Lindenhofer et al., 2024; Stouffer et al., 2026). This extended time window of symmetric proliferation results in heterogeneous lineage sizes from individual neural progenitors. Interestingly, progenitors as well as neurons are found in both larger and smaller clones, indicating that large lineages do not expand purely symmetrically to reach large cell numbers and supporting our findings that temporal adoption of neuronal cell fates are independent from clone sizes (Figure 4) (Delgado et al., 2021; Keefe et al., 2025; Lindenhofer et al., 2024). We show that during replenishment, under conditions in which healthy control progenitors compensate for halted growth of perturbed neighbouring progenitors, increased cell production is achieved through an increase in cell cycle speed, while temporal neuronal fate acquisition is maintained. This is remarkable, because even under conditions when an approximate 5-fold increase of cell production is required to regain normal tissue homeostasis, developmental timing is unchanged. Instead, the health status of neighbouring cells and local signals appear to dictate the speed of progenitors’ cell cycle. The capacity of progenitors to compensate cell production for neighbouring cells being perturbed ensures robust tissue development while facing consistent external and intrinsic disturbances. Considering developmental robustness as a selected evolutionary feature, it appears beneficial to uncouple neuronal fate acquisition from cell cycle control. Thereby, overall brain development, including the synchronized production of different neuronal subtypes, is maintained, while cell numbers can be adjusted as required for normal tissue development.

It is unclear what mechanisms drive compensatory cell cycle adjustment in progenitors to ensure normal growth. Here we suggest cell-cell and cell-ECM interactions to be part of this control. We identified several signaling pathways, including the PTN-PTPRZ1 axis. PTN has been shown in other contexts to act as a pro-proliferation factor by binding to and inhibiting pro-differentiation signals downstream of the PTPRZ1 receptor. PTN is transcriptionally upregulated in progenitors specifically during replenishment, likely supporting the replenishment function. However, PTN availability is also a limiting factor during replenishment, as we demonstrate here that further increasing PTN’s inhibitory activity on PTPRZ1 signaling boosts replenishment even further. It may be interesting to see if PTN also plays a role during adult brain injuries and whether additional boosting of PTN activity by MY10 may be supportive of brain injury recovery. However, given the various deregulated pathways during replenishment, it appears likely that a coordinated control through multiple pathways is required to fully drive replenishment dynamics during brain development.

### Limitations of the study

There are several limitations of our study. We investigate replenishment with an in vitro model system, brain organoids. Extrapolating any findings from brain organoids to human development requires care. Furthermore, our replenishment paradigm perturbs 80% of cells in the developing brain organoid simultaneously. In vivo, multiple individual and different perturbations are more likely to occur. These may include either mutations introduced during cell division or external insults that happen frequently and throughout development. Our paradigm allowed us to research tissue-mediated growth control in a controlled manner, with similar replenishment strategies used to explain the complex lineage composition in terms of size in vivo (Bizzotto et al., 2021; Breuss et al., 2022). It will be interesting to look at individual perturbation events of different quality in more detail in the future.

## RESOURCE AVAILABILITY

## Lead contact

Requests for further information and resources should be directed to and will be fulfilled by the lead contact, Christopher Esk

## Materials availability

This study did not generate unique reagents.

## ACKNOWLEDGEMENTS

We thank all members of the Esk and Edenhofer labs for technical expertise and feedback, particularly M. Suarez and T. Lindlbauer for expert lab managing. We thank Marcel Tisch for initial bioinformatic handling of scRNAseq data. We thank the VBCF NGS unit (www.viennabiocenter.org/facilities) for consultation and sequencing. Funding: B.L-A.C received Early Stage Funding from the University of Innsbruck (NF-10400-010). Work in N.A.’s laboratory is supported by Fellinger Krebsforschung, the Margaretha Hehberger cancer research funds (project # 24033) and the Elise Richter Program of the FWF (V 1041-B). Work in F.E.’s laboratory is supported by the Austrian Science Fund (FWF), including the Special Research Program SFB F78 NeuroStemModulation (10.55776/F78), the CACNA1D Research Group (10.55776/FG3500) and the 1000 Ideas Program (10.55776/TAI801) as well as support from the European Union through the Marie Skłodowska-Curie Actions (MSCA) program as part of the ARDRE doctoral training network. Work in C.E.’s laboratory is supported by the Austrian Science Fund (Principal Investigator Grant: DOI 10.55776/PAT1116425 and Research Group 10.55776/FG3500).

## AUTHOR CONTRIBUTIONS

Conceptualization: B.L-A.C., C.E.; Investigation: B.L-A.C., L.H., J.G., M.N., N.A., C.E.; Methodology: B.L-A.C., L.H., E.G., A.S., C.E.; Data curation: B.L-A.C., L.H., J.G., C.E.; Formal analysis: B.L-A.C., L.H., C.E.; Software: B.L-A.C., L.H.; Visualization: B.L-A.C., L.H., J.G., M.N., N.A., C.E.; Writing – original draft: B.L-A.C., L.H., C.E.; Writing – review & editing: B.L-A.C., L.H., M.N., N.A., F.E., C.E.; Supervision: N.A., F.E., C.E.; Funding acquisition N.A., F.E., C.E.

## DECLARATION OF GENERATIVE AI AND AI-ASSISTED TECHNOLOGIES IN THE WRITING PROCESS

During the preparation of this work some authors used ChatGPT (https://chatgpt.com) in order to improve readability of initial text drafts. After using this tool, the authors reviewed and edited the content as needed and take full responsibility for the content of the published article.

## METHODS

## EXPERIMENTAL MODEL AND STUDY PARTICIPANT DETAILS

### Ethics human fetal brain tissue

The use of fetal brain tissue for research was approved by the Ethics Committee of the Medical University of Vienna (EK 1161/2018). This study is part of the Neurobiobank of the Division of Neuropathology and Neurochemistry, Department of Neurology, Medical University of Vienna. Research use of biobanked samples was approved by the Ethics Committee of the Medical University of Vienna (EK 1636/2019), which provides a common broad consent (biobank consent) according to the Austrian Research Organization Act 2018, §2d, para 3.

### Cell Culture

Human embryonic stem cell (hESC) lines WA09 wild-type (“H9”) and H9 cells modified to carry EGFP and Puromycin-resistance genes in both AAVS1 loci (H9-AAVS-SA2A-puro-CAG-EGFP; “GFP-puro”) (Bagley et al., 2017) were obtained from Jürgen Knoblich’s lab at the Institute of Molecular Biotechnology, Vienna (IMBA) with permission from WiCell (www.wicell.org). Cell lines were regularly tested for mycoplasma, SNP-genotyped and contamination free. Cells were maintained on hESC-qualified Matrigel (Corning, cat. No. 354277) coated plates, with Stem MACS iPSC-Brew XF human medium (Miltenyi Biotec, cat. No. 130-104-368); incubated at 37°C and 5% CO_2_ conditions. Cells were split using Accutase (Thermo Fisher Scientific, cat. No. A1110501) and plated in iPSC-Brew medium supplemented with Y-27632 Rock-inhibitor (RI, Miltenyi, cat. No. 130-104-169).

### Brain organoid media

#### Neural Induction Medium (NIM)

DMEM/F12 (Thermo Fisher Scientific, cat. No. 21331046), 1% GlutaMAX (Thermo Fisher Scientific, cat. No. 35050038), 1% N2 supplement (Thermo Fisher Scientific, cat. No. 17502048), 1% MEM-NEAA (Sigma-Aldrich, cat. No. M7145-100ML), 1 μg/mL heparin (Sigma-Aldrich, cat. No. H3149-10KU), 1% Anti/Anti.

#### Improved-A medium (Imp-A)

50:50 DMEM/F12 : Neurobasal (Thermo Fisher Scientific, cat. No. 21103049), 1% GlutaMAX, 0.5% N2 Supplement, 2% B27 minus vitamin A (Thermo Fisher Scientific, cat. No. 12587010), 0.025% insulin (Sigma-Aldrich, cat. No. I9278-5ML), 0.1% 2-Mercaptoethanol (Thermo Fisher Scientific, cat. No. 21985023), 0.5% MEM-NEAA (Sigma-Aldrich, cat. No. M7145-100ML), and 1% Anti/Anti.

#### Improved+A medium (Imp+A)

50:50 DMEM/F12 : Neurobasal (Thermo Fisher Scientific, cat. No. 21103049), 1% GlutaMAX, 0.5% N2 Supplement, 2% B27 (Thermo Fisher Scientific, cat. No. 17504044), 0.025% insulin (Sigma-Aldrich, cat. No. I9278-5ML), 0.1% 2-Mercaptoethanol (Thermo Fisher Scientific, cat. No. 21985023), 0.5% MEM-NEAA (Sigma-Aldrich, cat. No. M7145-100ML), 0.1% sodium bicarbonate (Thermo Fisher Scientific, cat. No. 25080094), 70 μg/ml vitamin C (Sigma-Aldrich, cat. No. A4403-100MG) and 1% Anti/Anti.

#### Chimeric brain organoid generation

Brain organoids were generated following a mildly dorsalizing protocol (Esk et al., 2020; Lancaster et al., 2017; Lindenhofer et al., 2024) with modifications. WT and GFP-labeled puromycin-resistant cells were passaged at least twice after thawing, cultured to 70-80% confluency and brought into single cell suspensions using Accutase. Pelleted cells were resuspended in iPS-Brew supplemented with RI and Antibiotic-Antimycotic (Anti/Anti, Sigma-Aldrich, cat. No. A4403-100MG) and counted. H9-WT and H9-GFP-PuroR cell lines were mixed, aiming for a ratio of 80% WT to 20% GFP-PuroR cells per embryoid body (EB). A total of 10000 cells were seeded to form EBs in 96-well ultra-low-attachment U-bottom plates (VWR, cat. No. COR3-7007). For lineage-resolved scRNA-sequencing experiments, H9-GFP-puro cells were barcoded with a lentiviral library expressing a lineage barcode and a BFP reporter gene in a proportion to ensure that 0 or 1 unique lineage barcode integrated into each individual cell (Lindenhofer et al., 2024). BFP-positive, GFP-positive cells were sorted and used 48 hours later to generate mosaic EBs in a proportion of 80 WT : 15 GFP-PuroR : 5 GFP-PuroR-BFP-barcoded.

On day 3, half of the medium was exchanged with iPS-Brew without supplements. Day 6-10: Neural Induction Media (NIM), exchanged daily. Day 10: transfer organoids to 10 cm dishes treated with Anti-Adherence Rinsing Solution (StemCellTech, cat. No. #07010) containing NIM supplemented with 1% Matrigel (Corning, cat. No. 354234). Days 13-14: IMP-A media supplemented with CHIR-99021 (Axon Medchem, cat. No. Axon 1386). Days 16-25: IMP-A, changed every 3-4 days. Day 20-endpoint: culture organoids in suspension on an orbital shaker at 57rpm. Day 25-endpoint: IMP+A, changed every 3-4 days. For replenishment induction, organoids were continuously treated with 0.4 μg/ml puromycin (Sigma-Aldrich, cat. No. P8833-10MG) starting at day 16-17.

#### Organoid dissociation

At selected time points, organoids were dissociated by incubation in a 1:1 mixture of 1X Accutase and 0.9X Trypsin-EDTA (Sigma, cat. No. T3924-100ML) at 37°C on a Thermo-shaker (350 rpm) for 30 min up to 1.5 hours depending on the organoid day and size. To facilitate dissociation, organoids were gently pipetted every 8 min with P1000 and P200 pipettes until completely dissolved.

#### Fluorescence-activated cell sorting and flow cytometry

Sorting and flow cytometry measurements were performed using a BD FACSMelody or a Beckman Coulter Volumetric CytoFLEX. Cell suspensions of dissociated organoids were filtered through a 35µm strainer preceding measurement. For Hoechst 33342 quantifications, the signal of 100000 single-cell events was recorded. Data analysis was performed using Kaluza Analysis software (version 2.1).

#### Hoechst 33342 cell cycle staining

Dissociated organoids were spun down and resuspended in 1 ml of a 1:2000 Hoechst 33342 (ThermoFisher, cat. No. 62249) in DPBS -/- staining solution. After 30 min of incubation at 37°C protected from light, the staining solution was removed by pelleting the cells for 3 min at 1300 rpm and resuspending them in 200-500 μl FACS buffer (1xPBS + 0.5% BSA + 2mM EDTA), depending on the organoid size and stored on ice in the dark until flow cytometry analysis.

#### Histology and immunofluorescence

Organoids were fixed in 4% paraformaldehyde (PFA, Sigma, cat. No. 158127-500G) in PBS for 2 hours at room temperature, washed and preserved in PBS. After incubation in 30% sucrose in PBS at 4°C overnight, organoids were embedded in Tissue Tek O.C.T. compound (Science Services, cat. No. SA62550-01) and cryosectioned with a section thickness of 20 µm. For immunohistochemistry, sections were postfixed with 4% PFA for 20 min, followed by two washes with PBS. Organoid sections were permeabilized in blocking solution (PBS, 5% FBS (ThermoFisher, cat. No. A5256801), 5% BSA (Aplichem, cat. No. A1391), 0.01% Triton-X-100 (Sigma. Cat. No. X100-500ML), supplemented to contain 0.55% Triton-X-100 for 10 min and blocked in blocking solution for 45 min. Primary antibodies were diluted in blocking solution at the following dilutions: MAP2 (mouse, Sigma-Aldrich, 1:300), Ki-67 (rat, Thermo Fisher Scientific, 1:1000), PAX6 (rabbit, Thermo Fisher Scientific, 1:300/500), PTN (mouse, Santa Cruz, sc74443, 1:200) and incubated overnight at 4°C. Secondary antibodies were incubated at room temperature for 90 min at the following dilutions: Alexa Flour 647 Anti-mouse (donkey, Thermo Fisher Scientific, 1:500/1000), Alexa Flour 594 Anti-rabbit (donkey, Thermo Fisher Scientific, 1:500/1000), Alexa Flour 647 Anti-rat (goat, Thermo Fisher Scientific, 1:1000). Sections were counterstained with DAPI.

#### Imaging and analysis

Imaging was performed using a Leica DMi8 Inverted Microscope and an ORCA®-Flash4.0 LT3 Digital CMOS camera. PTN staining was imaged using a Zeiss Cell Observer Spinning Disk confocal microscope and a 25x objective. For imaging whole organoids, 10x magnification was used along with tile scans. Images of regions of interest were taken at 20x magnification. Images were pre-processed using Fiji (version 2.16.0). Further quantification analyses were performed using R (version 4.4.1) within the RStudio environment (version 2024.12.1+563). Fiji was used to set thresholds for each channel and condition, which were used to convert the images of each channel into binary tables. For all analyses, consistent thresholds between the conditions within each time point and batch were used. R was used to calculate the percentage of defined regions of interest (ROIs) positive for each marker as well as double- and triple-positive at pixel level. For cell composition analysis, ROIs were defined as the total vital organoid area, while for cell cycle analysis, only rosettes were considered.

#### Bulk RNA-seq samples

Organoids were washed in PBS, lysed in buffer RLT (Qiagen, cat. No. 79216) and RNA-seq libraries were prepared as before (Naas et al., 2025) using Lexogen’s Quantseq kit, including the UMI extension (Lexogen, cat. no. 015.384,081.96). Libraries were prepared following the user guidelines. Sequencing was performed on an Ilumina NovaSeqX machine at the VBCF NGS unit (www.viennabiocenter.org/facilities).

#### Bulk RNA sequencing

Transcripts were pre-processed using an adapted version of the Lexogen QuantSeq pipeline. The adapter sequences were trimmed (k=13 ktrim=r useshortkmers=t mink=5 qtrim=t trimq=10 minlength=20). The reads were aligned to a customized version of the Homo sapiens reference genome (GRCh38 primary assembly genome release 43 from gencode) including the transgenes EGFP-WPRE and 2A-Puro. Reads followed a deduplication step and final counting. A count matrix was constructed with all individual samples and used for QC and downstream analysis of the bulk RNA-seq data.

#### Pre-Processing and Downstream Analysis

Bulk RNA-seq analysis was performed using R (version 4.4.1) via the RStudio interface (version 2025.05.1+513). For the analysis, a cut-off of 100000 transcripts per sample was chosen and all genes with at least five transcripts per sample in at least two samples. Ensembl IDs were mapped to gene symbols using ‘biomaRt‘. Reads mapping to different Ensembl ID versions corresponding to the same gene were merged.

#### Sample clustering and gene expression heatmaps

By creating a DESeq2 object, the sequencing data were normalized. The ‘DESeq2’ package also includes variance estimation, model fitting, statistical testing, and multiple testing correction. For visualization, the data were transformed using the ‘vst’ function, and batch effects were removed using the ‘limma’ package. PCA plots were generated using ‘ggplot2’. Mitochondrial and ribosomal genes were excluded from plotting the 50 and 2000 most differentially expressed genes, which were defined with the ‘matrixStats’ package, in heatmaps using ‘pheatmap’.

#### Gene ontology scores

Gene symbols were converted into Entrez IDs and annotated to human genes using ‘AnnotationDbi’ and ‘org.Hs.eg.db’. Gene ontology analyses were performed with the function ‘enrichGO’ of the ‘clusterProfiler’ package. Additionally, ‘AnnotationDbi’ was applied to retrieve genes of GO terms of interest, and the top 50 genes were plotted in heatmaps using ‘pheatmap’. This allowed us to explore whether specific GO terms are affected among replenishment. To account for temporal changes, GO-term-associated genes were extracted and their average CPM over the different time points was calculated using ‘dplyr’. For each process, the top 100 genes with the highest variance were retrieved and displayed in heatmaps as average CPM for each subpopulation over time. Furthermore, the log2 ratios between puro-treated and control samples were calculated using ‘purrr’, reshaped with ‘tidyr’, and visualized in heatmaps using ‘ggplot2’. Additionally, ‘tibble’ and ‘grid’ were used for structure handling.

#### scRNA-sequencing

Sample preparation was conducted following the Fluent BioSciences PIPseq T10 3’ Single Cell RNA Kit v5.0. Organoids at day 27 of culture were dissociated in trypsin : accutase as previously reported (Lindenhofer et al., 2024) with extra supplementation of RNAse inhibitor at 0.2 units per µl, resuspended in PBS with 0.1% BSA and RNAse inhibitor, strained and FACS sorted for BFP-positive, GFP-positive cells into Fluent Cell Suspension Buffer. Between 16 and 20 thousand cells were sorted per sample. Libraries were prepared following the user guide. Sequencing was performed on an Ilumina NovaSeqX machine at the VBCF NGS unit (www.viennabiocenter.org/facilities).

#### scRNA-seq sample pooling and demultiplexing

Sequencing data was processed and demultiplexed using PIPseeker software (v 3.3.0, Fluent BioSciences) using reference genome GRCh38.

#### Pre-processing and downstream analysis

Analysis of unique molecular identifier (UMI) count matrices was conducted in R (version 4.4.1) using Seurat (version 5.1.0) (Hao et al., 2024). Following an established workflow (Naas et al., 2025) we first discarded cells in which more than 10% of all UMIs were assigned to only one gene. MALAT1 gene dominant counts were considered a sequencing artifact and removed from the dataset. Then, we filtered for high-quality cells performing doublet detection with Python Package “scrublet” (v0.2.3), followed by filtering for high-quality genes thresholding for number of uniquely detected genes (’nFeature’) between 500 and 5000, number of UMIs (’nCount’) between 500 and 10 000, percentage of mitochondrial reads between 0.1% and 15% and percentage of ribosomal reads between 0.1% and 50%. Additionally, genes expressed in less than 10 cells per sample were discarded. Control samples no puro 1 and no puro 2 comprised 7852 and 8002 cells respectively. Sample with puro 1 yielded only 1067 high-quality cells, but was kept as downstream analysis showed representation of all cell types at similar levels to with puro 2 sample, comprised of 6647 cells.

We merged count matrices from all for samples into a unique Seurat object. Cell-wise log-normalization was performed (“NormalizeData”) followed by the identification of top 3000 variable genes (“FindVariableFeatures”), from which ribosomal and mitochondrial genes were removed. We continued with cell-wise cell cycle annotation (“CellCycleScoring”), data scale (“ScaleData”) without regressing out cell cycle scores and we ran Pricipal component analysis (“RunPCA”). Based on the PCA elbow plots flattening for merged and individual samples for explained variance, the shared nearest neighbor (SNN) graph (“FindNeighbors”) and the Louvain clustering algorithm (“FindClusters”, with resolution 0.4) as well as the UMAP embedding (’RunUMAP’) were computed on the first 40 Principal Components. A resolution of 0.4 in the clustering algorithm was sufficient to distinguish main cell types present in our samples, yielding 13 clusters. Two outlier clusters contained cells that emerged from only 1-2 clones (see lineage analysis below) representing a viral integration artefact and were removed. The subsetted dataset was reanalyzed as before and yielded 11 clusters with high clone representation. Clusters were manually annotated based on the expression of marker genes, top genes per cluster, additional igraph (version 1.5.1) plot of the SNN graph (allows visual identification of transcriptionally close clusters) and initial UMAP Cell Cycle Scoring visualization of G2M- and S-scores per cluster.

Cluster contribution per sample was calculated extracting cell_counts. MAP2 and PAX6 mean expression levels per sample and condition were extracted from “FetchData“. Cell types were supergrouped into progenitor, excitatory and inhibitory-fated cell types based on previous cluster annotation. Pseudobulk gene expression profiles and differentially expressed genes (DEGs) were inferred using the default “FindMarkers” function with Wilcoxon statistics, comparing with puro vs no puro conditions, from which PTN showed marked increase in Radial Glia clusters and in with puro condition. Cell cycle analysis was conducted using Tricycle (Zheng et al. 2022) (version 1.10.0) and associated tutorial. Cell cycle position was estimated for all cells in the dataset (“estimate_cycle_position”) and plotted in the UMAP space (“plot_emb_circle_scale”). Cellular cell cycle stage densities among conditions were plotted for each supergroup of progenitors, excitatory and inhibitory-fated cells (“plot_ccposition_den”). Cell-to-cell communication scores and associated pathways and ligands-receptor were inferred using CellChat (Jin et al. 2021) (version 1.5.0), circlize (version 0.4.16) and associated github tutorials (Suoqin Jin, 2024 (‘Inference and Analysis of Cell-Cell Communication Using CellChat’, n.d.; ‘Comparison Analysis of Multiple Datasets Using CellChat’, n.d.)). Samples were merged by condition for comparative analysis. Cellchat objects were generated per condition, with a final number of 468 signaling genes identified in all samples for the analysis. Overexpressed genes and interactions were identified (“identifyOverExpressedGenes”, “identifyOverExpressedInteractions”), communication probabilities and centrality scores were computed (“computeCommunProb”, “computeCommunProbPathway”, “aggregateNet”, “netAnalysis_computeCentrality”) for each condition before merging into one dataset for comparative analysis. Cell populations with significant changes in sending or receiving signals were identified using scatter plot of incoming and outgoing interaction strengths (“netAnalysis_signalingRole_scatter”). To further identify altered signaling with distinct interaction strength, the overall information flow of each signaling pathway including several ligand-receptor pairs were compared (“rankNet”). Signaling roles of cell types in a specific pathway were visualized by plotting the computed centrality scores on a heatmap (“netAnalysis_signalingRole_network”).

#### Lineage analysis

For lineage-resolved analysis of the scRNA-seq library dataset, amplified lineage barcodes (LBs) and their reads were merged to their corresponding Seurat object cell barcodes (CBs). LBs with less than 50 reads were discarded. Only one dominant LB was kept per CB, unless the same CB had another LB associated that counted more than 10% of the total reads of the dominant LB, in which case both LBs were fused into one to mark the clone. Only LBs with more than 3 cells were kept for analysis. Lineage population analysis was performed as before (Pflug et al., 2024) with minor adjustments. Briefly, to analyze the lineage data at a population level, lineages sizes were normalized by fractioning each lineage size by the largest lineage size per sample, and lineage ranks were normalized so that largest lineage sits on x=0 and smallest on x = 1 per sample, so that normalized lineages could be plotted by descending size rank, and the elbow dividing fast-growing vs slow-growing lineages could be calculated following the first derivative threshold: Calculate the slope between consecutive points, then find the first point where the slope magnitude drops below a selected percentage of the initial slope. This percentage was marked for us at 10%.

#### Postmortem tissue

The fetal brain was fixed for three weeks at room temperature in 10% formalin, 9g/l NaCl and 3g/l ZnSO_4_. The tissue was then sliced and brain regions were embedded in paraffin. FFPE blocks were stored at room temperature and further sliced into 2µm sections.

#### Immunohistochemistry of postmortem tissue

PTN immunohistochemistry was performed manually according to standard protocols, as described previously (Takai et al., 2026). Briefly, paraffin-embedded sections were deparaffinized 2x for 10 minutes in Xylene and rehydrated in a descending ethanol gradient series. Endogenous peroxidase activity was blocked in 3% H2O2 in methanol for 10 minutes at room temperature (RT). Samples were further washed 3x in TBS, and antigen retrieval was performed for 20 minutes at 95°C in EDTA buffer (pH9.0, Dako, cat. No. K8004) using a PT Link module (Dako). Sections were washed 3x in TBS, before being incubated in blocking solution (PBS (diluted from 10x PBS, Morphisto, cat. No. 11232.00500), 10% Horse Serum (Thermo Fischer Scientific, cat. No. 26050088), 0.2% Triton X-100 (Sigma-Aldrich, cat. No. 108603) and 0.5% BSA (Sigma-Aldrich, cat. No. A7906) for one hour at RT (adopted from (Amberg and Hippenmeyer, 2021). PTN antibody was diluted 1:200 in staining solution (PBS, 5% Horse Serum, 0.2% Triton X-100 and 0.5% BSA and sections were incubated at 4°C over night. Samples were washed 3x PBS and the Dako Real EnVision Detection system (Dako, cat. No. K5007) was applied according to the manufacturer’s protocol. The horseradish peroxidase (HRP) conjugated secondary antibody was applied for 25 minutes at RT after which sections were washed and incubated in diaminobenzidine hydrochloride (DAB) chromogen for 10 minutes at RT. Nuclear counterstaining was performed using haematoxylin and sections were dehydrated in an ascending EtOH and Ester series. GFAP (rabbit, Dako, cat. No. Z0334) immunohistochemistry was performed using an autostainer Link 48 (Dako) at a dilution of 1:3000. All images were obtained on a digital slide scanner (NanoZoomer-S20, Hamamatsu, cat. No. C16300-01) using the 40x objective.

---

**Supplementary Figure 1.**
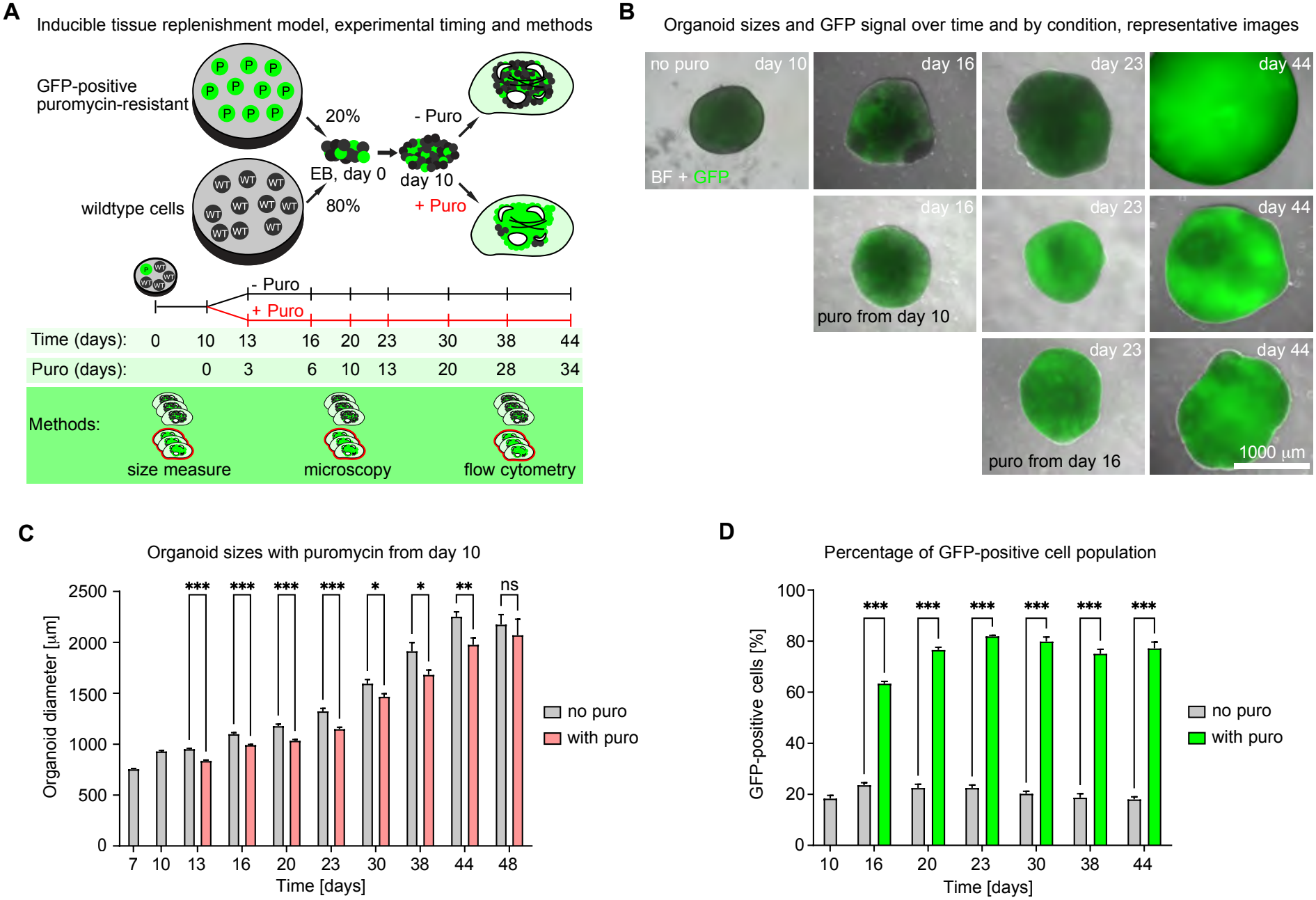
Full brain organoid size rescue after puromycin-induced depletion starting at day 10 of culture. (A) Scheme of brain organoid inducible replenishment paradigm from day 10 onwards: Brain organoids were generated with 80% WT cells and 20% GFP-labelled, puromycin-resistant cells and treated from day 10 of culture onwards with puromycin to selectively inhibit 80% WT cells of organoids. Samples were collected and analyzed at puromycin treatment starting day 10 and analyzed at the indicated time point after perturbation. (B) Representative images on BF and GFP signal of no puro and with puro treated organoids at indicated time points of culture. (C) Mean diameter size measurements in control and perturbed brain organoids over time. N=18-24; 9-12 organoids from 2 independent experiments. Mean ± SEM. Two-tailed unpaired Student’s t-test; *p < 0.05, **p < 0.01, ***p < 0.001, n.s., not significant. (D) Percentage of GFP-positive cells in dissociated brain organoids at different time points assessed by flow cytometry. N=6, triplicate whole organoid measurements from 2 independent experiments. Mean ± SEM. Two-tailed unpaired Student’s t-test; *p < 0.05, **p < 0.01, ***p < 0.001, n.s., not significant.

**Supplementary Figure 2.**
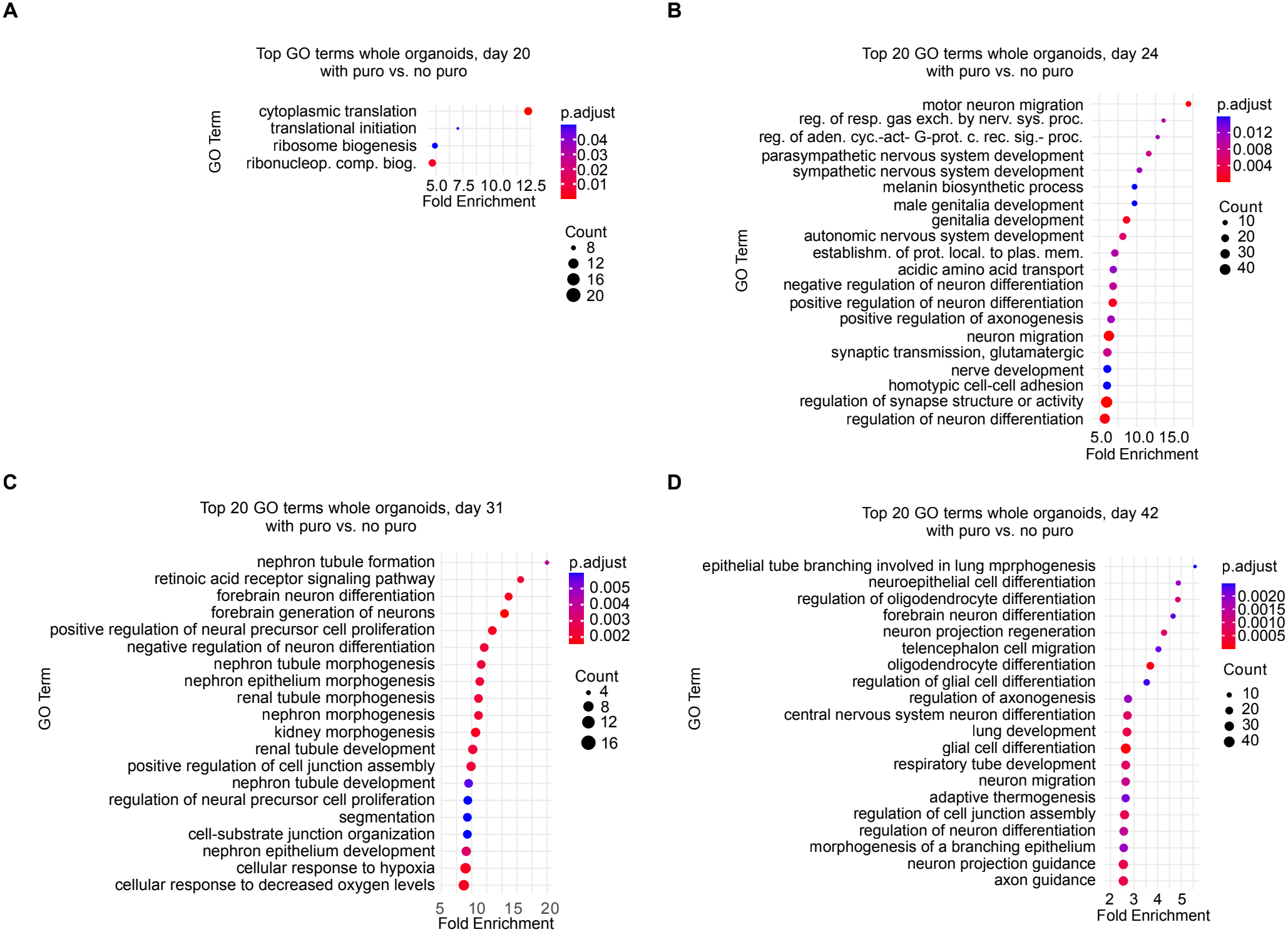
GO Term analysis of differentially expressed genes in treated (with puro) / control (no puro) brain organoids by time point. (A-D) Top Gene Ontology (GO) terms of differentially expressed genes between puromycin-treated (with puro) and control (no puro) organoids at different time points indicated. Day 20 (A), day 24 (B), day 31 (C), day 42 (D).

**Supplementary Figure 3.**
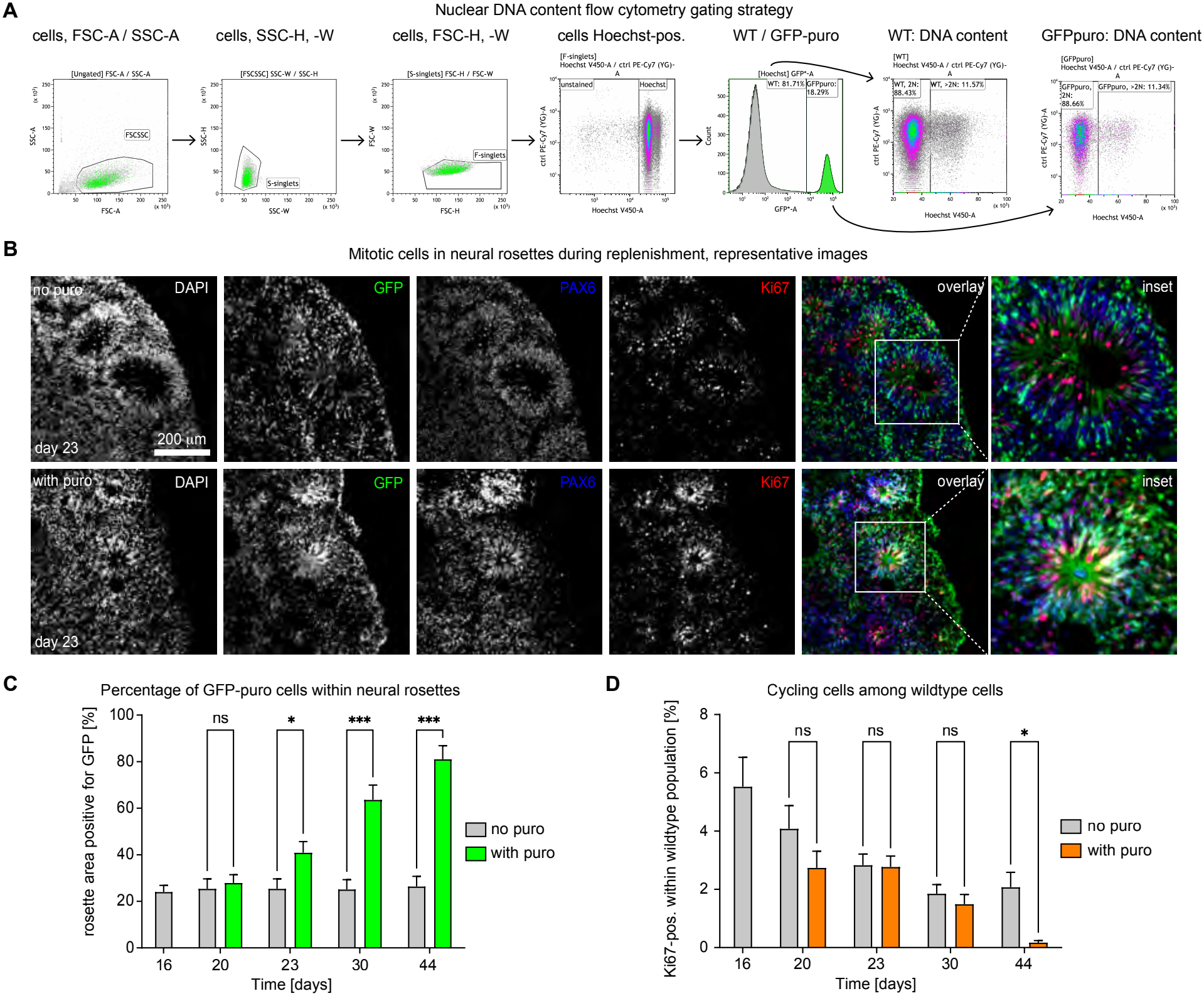
Replenishing cells tune their cell cycle to compensate growth perturbation. (A) Gating strategy for DNA content measurements in organoids. (B) Representative images of GFP-positive cells, with neural progenitor marker PAX6 and mitotic marker Ki67, in rosettes of day 23 organoids in no puro and with puro conditions. (C) Proportion of GFP-positive area of rosettes analyzed for Ki67 signal. N=18, 3 ROIs from 3 organoids from 2 independent experiments. Mean ± SEM. Two-tailed unpaired Student’s t-test; *p < 0.05, **p < 0.01, ***p < 0.001, n.s., not significant. (D) Proportion of Ki67-positive, GFP-negative area within progenitor niches in perturbed and control organoids over time. N=18, 3 ROIs from 3 organoids from 2 independent experiments. Mean ± SEM. Two-tailed unpaired Student’s t-test; *p < 0.05, **p < 0.01, ***p < 0.001, n.s., not significant.

**Supplementary Figure 4.**
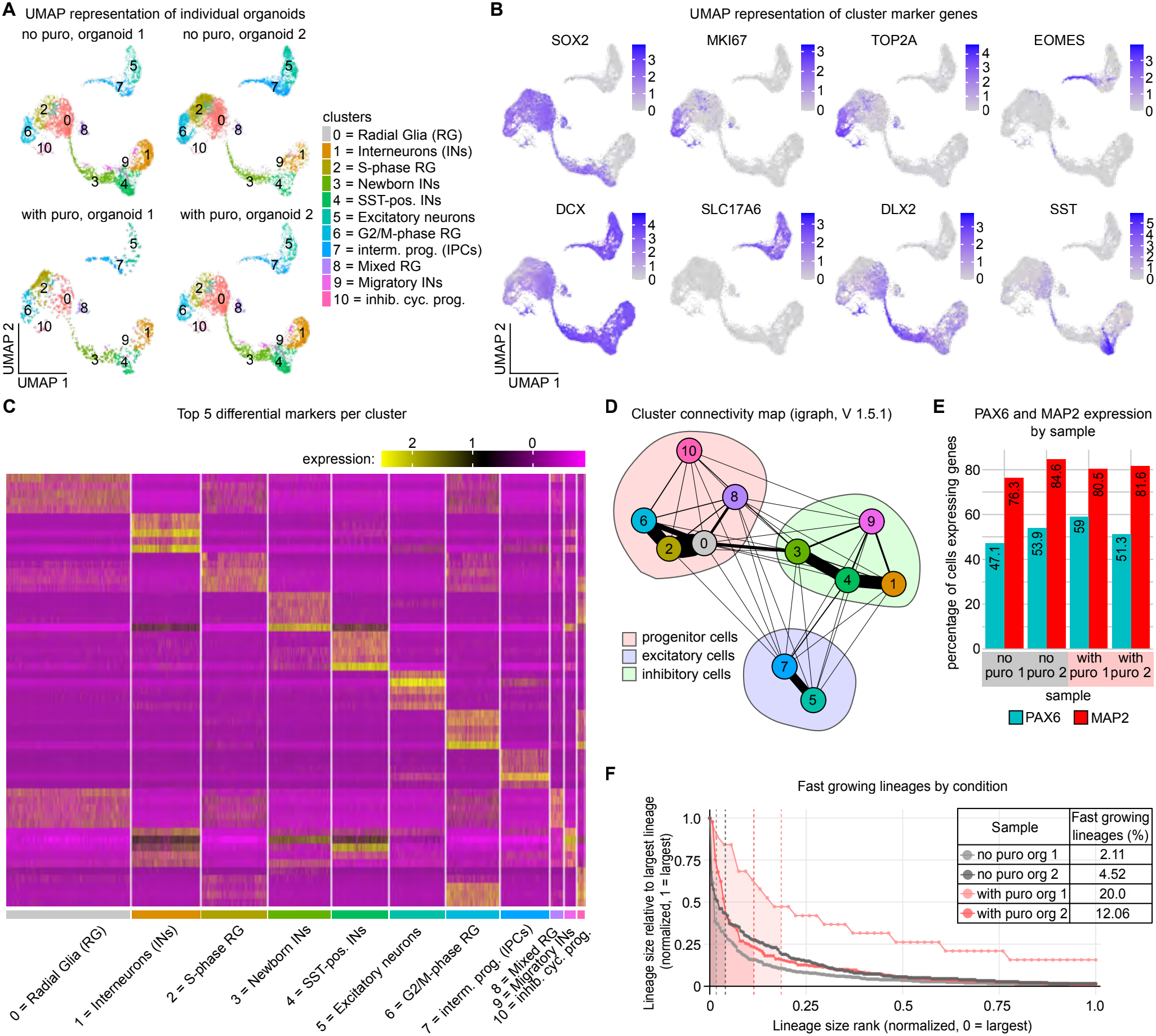
Additional characterization of scRNA-seq samples of replenishing organoids 10 days post perturbation. (A) UMAP plot representation of individual sample contributions to merged dataset. (B) UMAP plots on exemplary cell type markers. SOX2 for neuronal progenitors. MKI67 and TOP2A for mitotic cells. EOMES for intermediate progenitor cells. DCX for early neurons. SLC17A6 for excitatory neurons. DLX2 and SST for inhibitory interneurons. (C) Heatmap of top 5 differential markers’ gene expression per cluster. (D) Cluster connectivity graph based on igraph, V1.5.1., indicating transcriptomic similarity by connecting lines’ width and length. Grouping of superclusters indicated. (E) Percentage of cells with detected mRNA expression for PAX6 and MAP2 by sample. (F) Lineages from no puro and with puro organoids normalized by respective largest lineage ranked by size and color-coded as indicated. Vertical lines mark the transition of fast growing to slow growing lineages.

**Supplementary Figure 5.**
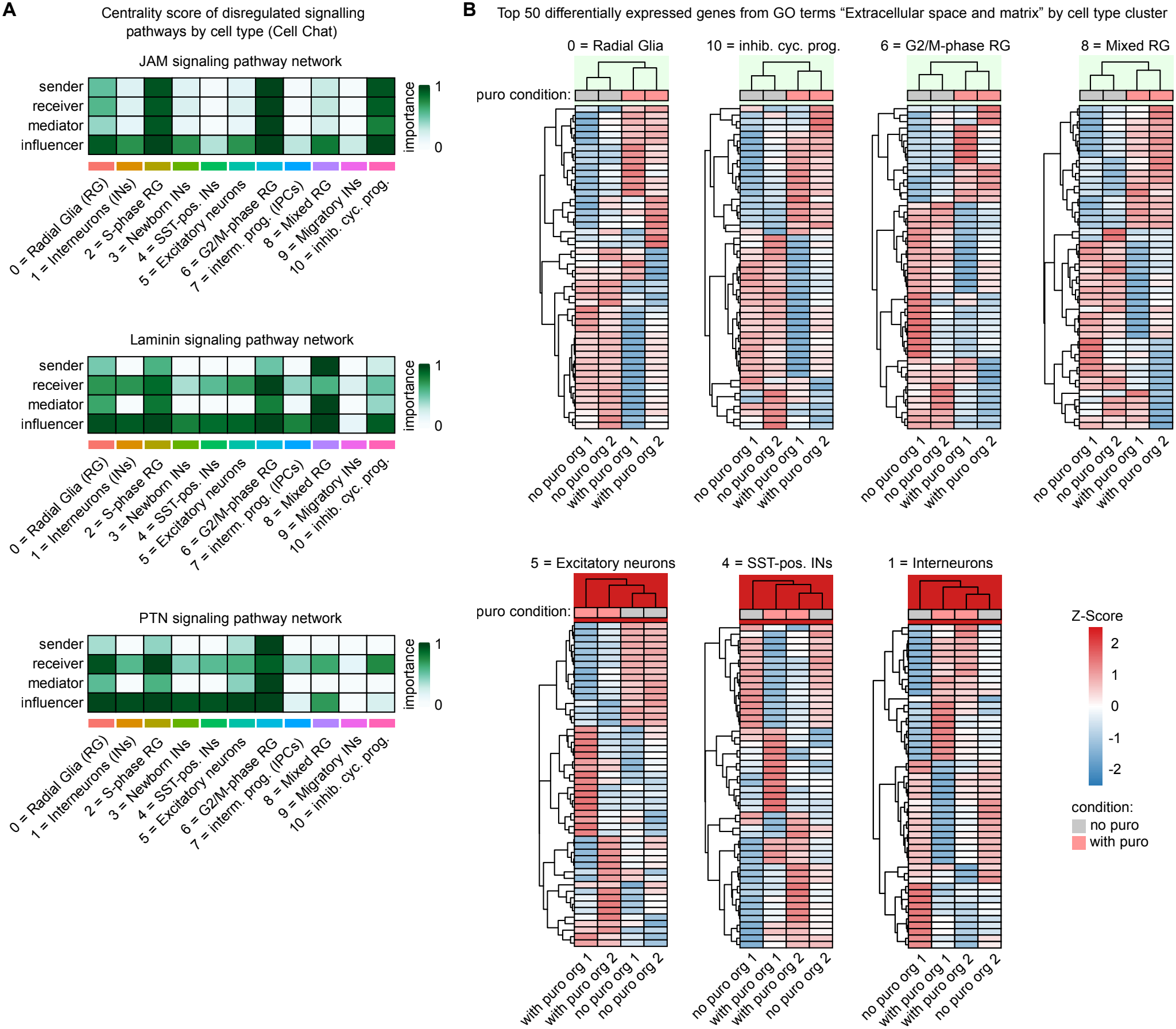
Additional analysis of replenishing cells’ cellular interactions and signaling. (A) JAM, LAMININ and PTN signaling network heatmaps representing relative importance from 0 to 1 of each cell type for network roles as sender, receiver, mediator or influencer (Cell Chat). (B) Unbiased heatmap clustering of samples divided by cell type, based on top 50 differentially expressed genes extracted from the GO-terms “Extracellular matrix” and “Extracellular space”.

**Supplementary Figure 6.**
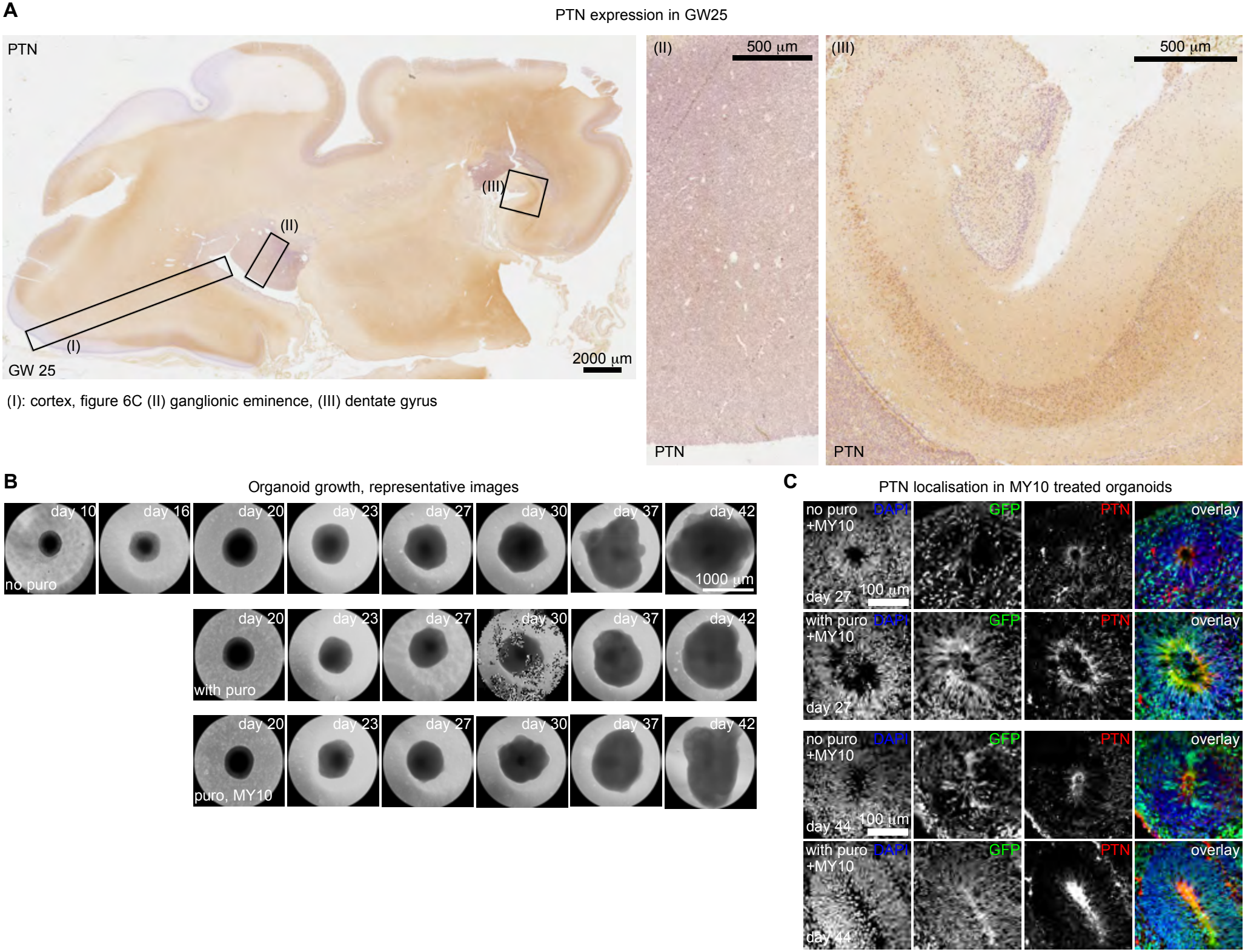
Additional analysis of PTN localization and activity. (A) Whole brain hemisphere from a human GW 25 fetal brain stained for PTN protein (DAB) and nuclei (haematoxylin). Indicated inset I (dorsal cortex) is displayed in figure 6C, indicated inset II (ganglionic eminence) and indicated inset III (dentate gyrus) are indicated. (B) Representative bright field (BF) images of brain organoid growth over time. Treatments no puro, with puro, with puro and MY10 indicated. (C) Representative images of PTN protein localization in no puro and with puro and MY10 conditions in day 27 and day 44 brain organoid neural rosettes.

